# CGLR-PLA: Chemistry-Guided Local Rewiring and Geometry-Aware Interaction Representation for Protein–Ligand Binding Affinity Prediction

**DOI:** 10.64898/2026.11.29.770058

**Authors:** Jingzhuo Ding, Marko Zolo Gozano Untalan, Xueer Zhang, Danilo Vasconcellos Vargas

## Abstract

Predicting protein–ligand binding affinity is an important task in drug discovery. However, effectively combining chemical compatibility and spatial proximity in graph construction, while retaining distinct molecular and interaction representations, remains a modeling challenge. In this study, we propose CGLR-PLA, a structure-based framework integrating chemistry-guided local rewiring, geometry-aware graph encoding, and decoupled molecular and interaction readout. The proposed rewiring strategy uses chemical compatibility to determine ligand-specific intermolecular degrees and spatial proximity to select neighboring pocket atoms, so that contacts associated with recognized interaction patterns and contacts selected by proximity alone coexist in the same graph. A geometry-aware graph encoder learns atom-level representations from the resulting unified complex graph. A decoupled readout then separately aggregates ligand, pocket, and intermolecular contact representations for binding affinity prediction. Experimental results on CASF-2016, CASF-2013, and CSAR-HiQ subset show that CGLR-PLA performs favorably against the evaluated baseline methods in both predictive accuracy and affinity ranking. Ablation studies further support the contributions of chemistry-guided graph construction, geometry-aware encoding, and decoupled readout to the overall predictive performance.

## 1 Introduction

Protein–ligand binding affinity (PLA), which quantifies the strength of association between a ligand and its target protein, guides compound screening and lead optimization [1, 2]. However, experimental affinity measurements are time-consuming and expensive, while rigorous physics-based calculations are computationally demanding [3, 4]. These limitations have motivated the development of computational methods for predicting binding affinity from molecular properties and structural information [5].

Traditional scoring functions estimate binding affinity using predefined physicochemical terms, with their accuracy depending on the functional forms and parameterization [6–8]. Machine learning methods, such as RF-Score, subsequently learned binding affinity from intermolecular contact descriptors [9], while *K*_DEEP_ and Pafnucy applied convolutional neural networks to three-dimensional atomic grids [10, 11]. Without requiring bound complex structures, DeepDTA and GraphDTA employed molecular sequences and ligand graphs for affinity prediction [12, 13], while attention-based models further explored drug–target relationships [14–16]. Nevertheless, sequence-based and isolated ligand graph representations cannot directly capture the three-dimensional spatial arrangement of ligand and binding-pocket atoms within a specific complex.

To exploit three-dimensional complex structures, several graph-based models have been developed for binding affinity prediction [17]. InteractionGraphNet (IGN) sequentially learns intramolecular and intermolecular relationships [18], while the Geometric Interaction Graph Neural Network (GIGN) integrates covalent and noncovalent interactions through geometric message passing [19]. Other approaches focus on alternative interface definitions and architectures, such as constructing proximity-based ligand–receptor graphs in Proximity Graph Networks (PGN) [20] or combining chemically informed graphs with parallel convolution and attention in PRGNet [21]. Together, these advances underscore that effectively coordinating intermolecular graph construction, geometric encoding, and readout aggregation is central to structure-based affinity prediction.

Intermolecular graph connectivity is commonly defined using spatial proximity, predefined chemical interaction criteria, or a combination of both. Distance-based construction captures local spatial neighborhoods, whereas chemically constrained construction retains only contacts matching recognized interaction patterns [22, 23]. When the same chemical rules govern both edge selection and edge annotation, chemical descriptors distinguish interaction types but cannot contrast annotated interactions against adjacent, unannotated atom pairs. Conversely, purely distance-based construction ignores chemical compatibility when allocating intermolecular contacts. Addressing both limitations requires jointly designing intermolecular topology and chemical edge representations.

Once the interaction graph is constructed, predictive performance depends on how structural information is propagated and aggregated. Graph topology determines the neighborhoods accessible during message passing [24], while geometry-aware architectures integrate atomic identities, covalent connectivity, and interatomic distances into unified node embeddings [25, 26]. During readout, however, global node pooling collapses all atoms into a single vector without distinguishing ligand, pocket, and interface contributions [27]. Because ligand and pocket nodes summarize their respective molecular contexts whereas contact representations capture specific intermolecular pairs and their edge attributes [28], effective affinity prediction calls for joint geometric encoding paired with decoupled molecular and interaction aggregation.

In this study, we develop CGLR-PLA, a structure-based protein–ligand binding affinity prediction framework that integrates chemistry-guided local rewiring, geometry-aware graph encoding, and decoupled molecular and interaction readout. The main contributions of this study are summarized as follows:

1. **Chemistry-guided local rewiring**. We introduce CGLR to separate chemistry-informed degree allocation from geometry-based neighbor selection. This strategy preserves ligand-side intermolecular degrees relative to the chemically constrained reference graph while incorporating both chemically annotated and unannotated proximity contacts, enabling chemical edge descriptors to distinguish recognized interactions from proximity-only neighbors.
2. **Geometry-aware graph encoding**. We employ a geometry-aware encoder to jointly learn atomic representations over ligand-internal, pocket-internal, and intermolecular connections, integrating atomic features, edge attributes, and interatomic distances during message passing.
3. **Decoupled molecular and interaction readout**. We separately summarize ligand and pocket embeddings via mean and max pooling, while aggregating intermolecular contact representations through attention-based weighting. The resulting molecular and contact summaries are then fused for binding affinity regression.

We systematically evaluate CGLR-PLA on CASF-2016, CASF-2013, and CSAR-HiQ through benchmark comparisons, comprehensive ablation studies, and graph-level analyses. The ablation results reveal a consistent interaction between intermolecular graph topology and chemical edge features: chemical descriptors reduce prediction error under CGLR but increase it under the original chemically constrained topology. Structural analyses further demonstrate that CGLR reorganizes intermolecular connectivity while preserving ligand-side contact degrees and incorporating both chemically annotated and unannotated proximity contacts. These findings identify the topology-dependent predictive utility of chemical edge features as an important contributor to the performance of CGLR-PLA and highlight the importance of jointly designing graph connectivity and chemical interaction representations for protein–ligand binding affinity prediction.

## 2 Methods

### 2.1 Overview of the Model

We introduce a graph-based framework for protein–ligand binding affinity prediction, as illustrated in Figure 1a. The model consists of four main stages: complex graph construction (Section 2.2), graph feature extraction (Section 2.3), decoupled molecular and interaction readout (Section 2.4), and binding affinity regression (Section 2.5).

**Figure 1:**
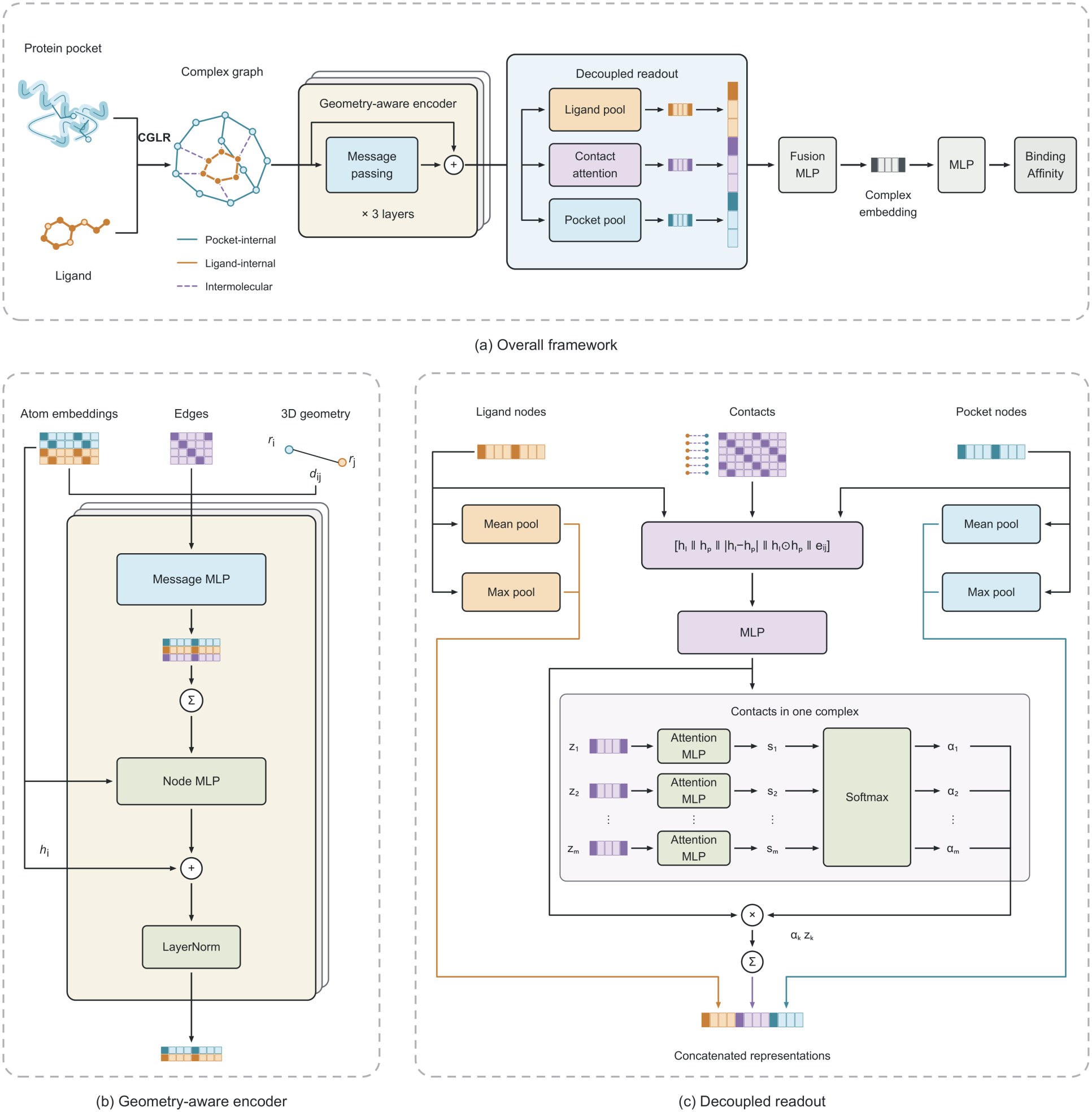
Overview of CGLR-PLA for protein–ligand binding affinity prediction. (a) Chemistry-guided local rewiring (CGLR) constructs a unified complex graph containing pocket-internal, ligand-internal, and intermolecular edges. Graph encoding and decoupled readout produce a complex representation for affinity regression. (b) Three geometry-aware message-passing layers update atom embeddings using edge attributes and pairwise Euclidean distances. Incoming messages are summed, followed by a node-update multilayer perceptron (MLP), residual addition, and layer normalization. Atomic coordinates remain fixed. (c) Mean and max pooling separately summarize ligand and pocket embeddings. Each selected intermolecular contact is encoded from its endpoint embeddings, their absolute difference, their element-wise product, and the edge attributes. A shared attention MLP scores contacts, and softmax normalization within each complex provides weights for contact aggregation. The molecular and contact summaries are concatenated and processed by a fusion MLP and layer normalization. The resulting complex embedding is supplied to the regression MLP shown in (a).

In the first stage, the ligand and protein pocket are represented as a unified atom-level complex graph. Intramolecular connectivity is retained within the ligand and pocket, while intermolecular edges are constructed using the proposed Chemistry-Guided Local Rewiring (CGLR) strategy, which combines chemistry-informed degree allocation with spatially guided connectivity. The resulting graph is processed by a geometry-aware graph encoder to learn atom-level representations from molecular connectivity, edge features, and three-dimensional structural information. These representations are then aggregated separately for the ligand, protein pocket, and intermolecular contacts through a decoupled readout before being integrated for affinity regression.

### 2.2 Chemistry-Guided Local Rewiring for Complex Graph Construction

For graph construction, each protein–ligand complex is represented as an atom-level graph containing the ligand, the surrounding protein pocket, and the contacts between them. The ligand and pocket are treated as separate molecular components, with intramolecular edges preserving local covalent connectivity. Intermolecular edges are introduced between ligand and pocket atoms to represent local protein–ligand contacts.

#### 2.2.1 Protein Pocket Representation

The protein binding pocket is represented at the atomic level. Water molecules and explicit hydrogen atoms are removed before graph construction. For atoms with alternative locations, the conformer with the highest occupancy is retained, and atoms with invalid or non-finite coordinates are excluded.

Each pocket atom is encoded by a 108-dimensional feature vector describing atom type, implicit valence, chirality, atomic degree, formal charge, hydrogen count, radical electrons, hybridization state, aromaticity, and ring membership. Detailed definitions are provided in Supporting Information Table S1. Three-dimensional atomic coordinates are retained for subsequent geometric feature extraction. Pocket-internal edges are defined according to the covalent connectivity of the processed pocket structure and represented in both directions for message passing.

#### 2.2.2 Ligand Molecular Representation

The ligand is represented as an atom-level molecular graph using its three-dimensional structure in the protein–ligand complex.

Each ligand atom is encoded using the same 108-dimensional feature representation as the pocket atoms. Ligand-internal edges are defined by molecular bonds in the input ligand structure and added in both directions for message passing. The ligand and pocket coordinates are retained in the same complex coordinate system, allowing their relative positions to be used directly for intermolecular candidate selection and distance-based edge features.

#### 2.2.3 Pocket–Ligand Interaction Edge Construction

Pocket–ligand interaction edges are constructed only between heavy atoms. For each ligand atom *l*_*i*_, pocket atoms within 5.0 Å are collected as spatial candidates:

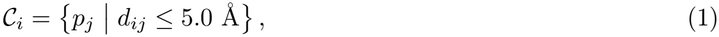

where *d*_*ij*_ is the Euclidean distance between ligand atom *l*_*i*_ and pocket atom *p*_*j*_.

Each candidate pair is evaluated using five binary chemical interaction descriptors: hydrogen-bond, hydrophobic, salt-bridge, aromatic, and van der Waals contacts. The chemical descriptor vector is defined as

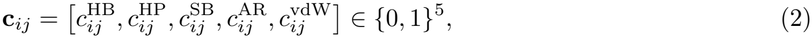

where each element takes the value 1 when the corresponding interaction criterion is satisfied and 0 otherwise. The first four interaction descriptors may coexist, whereas the van der Waals descriptor is assigned only when none of these four criteria is satisfied. The complete atomic compatibility rules and interaction-specific distance thresholds are provided in Supporting Information Table S2.

A candidate pair is considered chemically compatible if at least one of the five descriptors is present. Chemical compatibility is expressed as

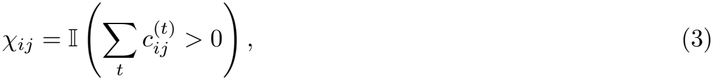

where I(·) is the indicator function and the summation runs over the five chemical interaction descriptors. Thus, *χ*_*ij*_ = 1 identifies a chemically compatible atom pair, whereas *χ*_*ij*_ = 0 indicates that none of the predefined interaction criteria is satisfied.

For ligand atom *l*_*i*_, CGLR determines the number of intermolecular connections as

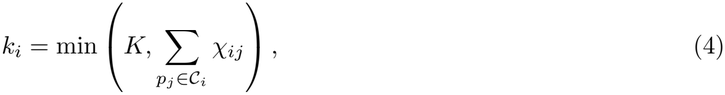

where *K* = 6 is the maximum intermolecular degree assigned to a ligand atom.

Chemical compatibility determines *k*_*i*_, but chemically compatible candidates are not necessarily retained as the final endpoints. Instead, CGLR connects ligand atom *l*_*i*_ to the *k*_*i*_ spatially nearest pocket atoms within the complete candidate set:

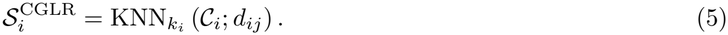

In this way, chemical compatibility determines the intermolecular degree of each ligand atom, while local geometry determines its final pocket neighbors (Figure 2a).

**Figure 2:**
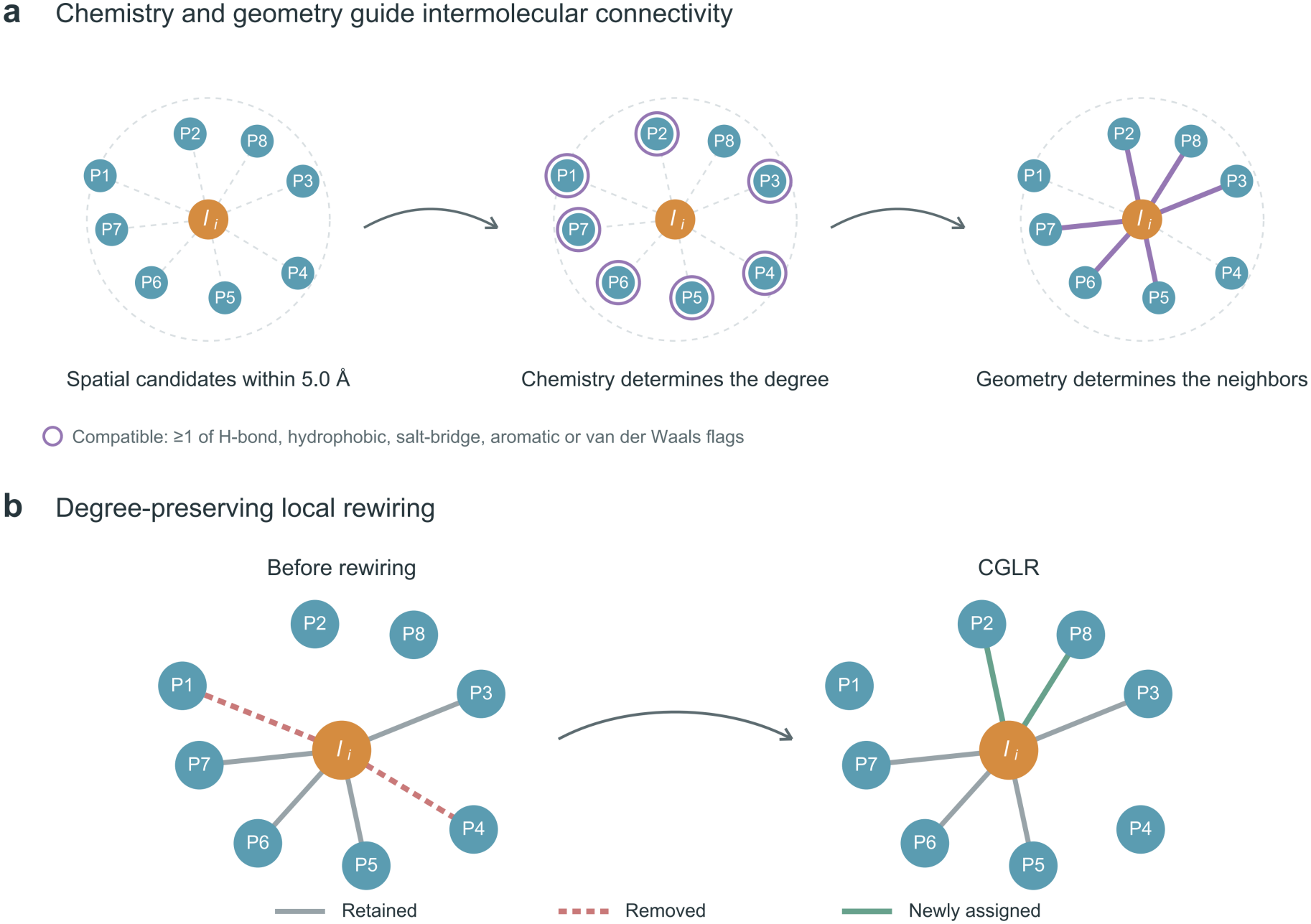
Chemistry-informed degree allocation and geometry-based local rewiring. (a) Pocket heavy atoms within 5.0 Å of ligand heavy atom *l*_*i*_ form the spatial candidate set. Purple outlines indicate compatibility under at least one hydrogen-bond, hydrophobic, salt-bridge, aromatic, or van der Waals criterion. The number of compatible candidates, 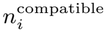, determines the ligand-side intermolecular degree, 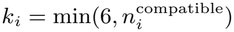). CGLR selects the *k*_*i*_ nearest pocket atoms from the entire candidate set. Seven of eight candidates are compatible in this example, giving *k*_*i*_ = 6. The selected neighbors include P8, whose five chemical descriptors are zero. (b) Comparison of the chemistry-defined reference graph and CGLR. Four connections are retained (P3, P5, P6, P7), two are removed (P1, P4), and two are newly assigned (P2, P8). Ligand-side intermolecular degrees and the total number of selected pairs are preserved, while atomic coordinates remain unchanged. Node positions and chemical flags are schematic; displayed separations do not encode the three-dimensional distances used for neighbor selection. Edges denote the selected intermolecular message-passing connections.

A chemistry-defined reference graph is constructed from the same spatial candidates for controlled comparison. In the reference graph, only chemically compatible pairs are eligible for selection, with interaction-type priorities and interatomic distances determining the retained contacts. CGLR preserves the ligand-side intermolecular degrees and total number of selected contact pairs in the reference graph while allowing their pocket endpoints to change (Figure 2b). Consequently, the two constructions differ in their intermolecular connectivity rather than graph sparsity. The fraction of reference contacts whose pocket endpoints are replaced by CGLR is referred to as the rewiring ratio. The reference selection procedure is detailed in Supporting Information Section 1.1.

The selected connections define the message-passing neighborhoods and need not satisfy the chemical compatibility criteria. Chemical descriptors are assigned to all selected contacts. If a selected pair does not satisfy any of the five predefined interaction criteria, its chemical descriptor vector is set to zero, while its geometric features remain available for message passing. Such contacts are referred to as unannotated contacts, and are equivalently described as carrying all-zero chemical interaction flags. The selected intermolecular connections therefore comprise both chemically annotated and unannotated contacts.

Each graph edge is represented by a 24-dimensional feature vector:

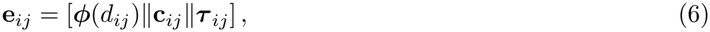

where ***ϕ***(*d*_*ij*_) ∈ ℝ^16^ is a Gaussian radial basis representation of interatomic distance, **c**_*ij*_ ∈ ℝ^5^ contains the chemical interaction descriptors, and ***τ***_*ij*_ ∈ ℝ^3^ identifies pocket-internal, ligand-internal, and pocket–ligand edges. The radial basis parameters and edge-feature definitions are provided in Supporting Information Table S2.

Pocket–ligand edges are represented in both directions during message passing, whereas each selected intermolecular contact pair is recorded once for interaction-level aggregation.

### 2.3 Geometry-Aware Complex Graph Feature Extraction

The constructed protein–ligand complex graph is processed using a geometry-aware invariant message-passing encoder inspired by EGNN[26] (Figure 1b). The three-dimensional atomic coordinates are kept fixed throughout the network and are used to compute pairwise Euclidean distances. Consequently, the message-passing operation incorporates geometric information while remaining invariant to global translations and rotations of the complex.

The initial representation of each atom is obtained by projecting its input feature vector into a hidden space:

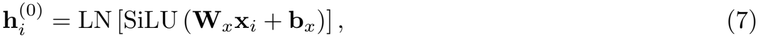

where LN denotes layer normalization and the hidden dimension is 256.

For a directed edge from atom *j* to atom *i*, the message at layer *l* is computed as

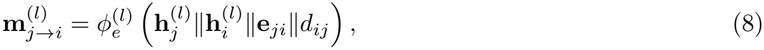

where 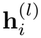 denotes the hidden representation of atom *i*, **e**_*ji*_ is the corresponding edge feature, and *d*_*ij*_ denotes the Euclidean distance between the fixed coordinates of atoms *i* and *j*. In addition to the radial basis expansion encoded in **e**_*ji*_, the scalar Euclidean distance *d*_*ij*_ is explicitly provided to the message function to preserve direct geometric scale information.

The message function 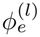 is implemented as a two-layer MLP:

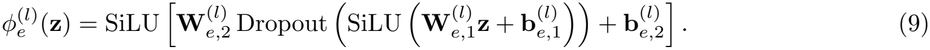

Incoming messages are summed for each destination atom:

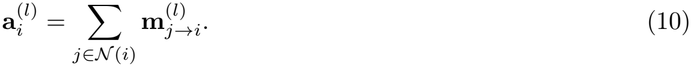

The node representation is subsequently updated using the current representation and aggregated message:

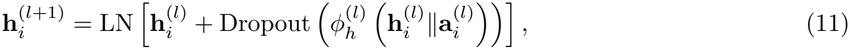

where 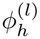 is a two-layer node-update MLP consisting of a linear layer, SiLU activation, dropout, and a final linear layer. Residual addition and layer normalization are applied after the update.

After three message-passing layers, the atom-level representations are retained without global graph pooling. Ligand, pocket, and intermolecular contact information are instead summarized separately by the decoupled readout described in Section 2.4.

### 2.4 Decoupled Molecular and Interaction Readout

The unified complex graph enables information exchange between ligand and pocket atoms during message passing. However, directly pooling all atomic representations into a single graph-level vector does not explicitly distinguish information derived from the ligand, protein pocket, and intermolecular contacts. To retain these distinctions, we adopt a decoupled aggregation strategy that separately summarizes the two molecular components and their intermolecular connections (Figure 1c).

Specifically, mean and max pooling are independently applied to the ligand and pocket node representations. In parallel, intermolecular contact representations are constructed from their endpoint features and edge attributes and subsequently aggregated through an attention mechanism. The resulting molecular and interaction representations are combined to obtain the final complex-level representation.

For each molecular component *M* ∈ {*L, P*}, mean and max pooling are defined as

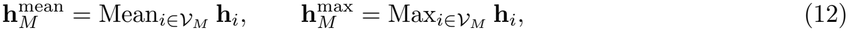

where **h**_*i*_ denotes the final atomic representation obtained from the graph encoder.

For each pocket–ligand contact (*i, j*) ∈ ℰ_*PL*_, the ligand and pocket endpoint features are combined with their absolute difference, element-wise product, and corresponding edge attributes:

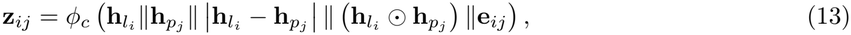

where ⊙ denotes element-wise multiplication. The contact encoding function *ϕ*_*c*_ is implemented using a two-layer MLP with SiLU activations and dropout:

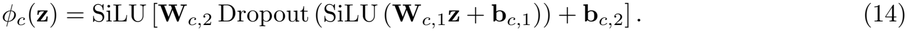

A learnable attention function then assigns a scalar score to each contact representation:

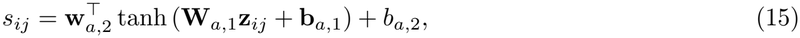

where the attention MLP consists of two linear layers with a Tanh activation. The attention weights are normalized over all pocket–ligand contacts within each complex, and the interaction representation is obtained as

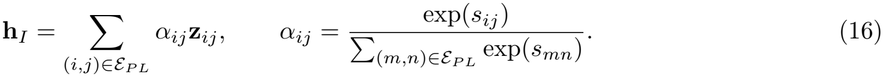

The ligand and pocket mean and max features are finally combined with the interaction representation:

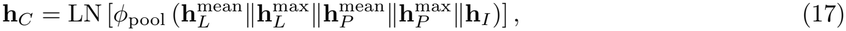

where the fusion function *ϕ*_pool_ is a two-layer MLP:

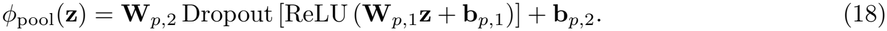

The resulting complex representation **h**_*C*_ integrates molecular-level and contact-level information and is used for binding affinity regression.

### 2.5 Binding Affinity Regression

The ligand, pocket, and interaction information integrated by the decoupled readout forms the final complex representation for affinity prediction. This representation is passed through a three-layer fully connected regression network. Dropout with a rate of 0.2 is applied to the output of each of the first two layers, which use ReLU activation, while the final linear layer produces a single scalar representing the predicted binding affinity.

### 2.6 Implementation Details and Training Setup

The model was implemented using PyTorch 2.6.0 with CUDA 12.4 and PyTorch Geometric 2.7.0. All experiments were conducted on a workstation equipped with an NVIDIA GeForce RTX 3090 GPU with 24 GB of memory, an Intel Core i9-10900K CPU, and 64 GB of system memory.

The model was trained using the AdamW optimizer and mean squared error (MSE) as the loss function. The initial learning rate was set to 7 × 10^−5^ with a weight decay of 1 × 10^−5^, and the batch size was 32. Training was performed for a maximum of 500 epochs. Gradients were clipped to a maximum norm of 5.0. The learning rate was adjusted using the ReduceLROnPlateau scheduler with a reduction factor of 0.5 and a patience of 10 epochs, with a minimum learning rate of 1 × 10^−6^. Early stopping was applied when the validation MSE did not improve for 20 consecutive epochs, and the checkpoint with the lowest validation MSE was retained for subsequent evaluation.

Experiments were repeated using three random seeds. Random number generators in Python, NumPy, and PyTorch were initialized with the corresponding seed, and deterministic settings were enabled for CUDA operations to improve reproducibility. (Detailed model and training hyperparameters are provided in Supporting Information Table S3.)

### 2.7 Datasets and Evaluation Metrics

PDBbind v2020[29] was used for model training and validation. The database provides − log_10_(*K*_*d*_*/K*_*i*_) as the affinity value for each protein–ligand pair. After structural preprocessing and sample filtering, the training and validation sets contained 17,837 and 999 protein–ligand complexes, respectively. CASF-2016[30], containing 285 complexes, was used as the primary test set. Additional evaluations were conducted on CASF-2013 (195 complexes)[31] and an 88-complex subset of CSAR-NRC HiQ[32] obtained by excluding complexes that overlapped with the training set.

Model performance was evaluated using six metrics: concordance index (CI), Pearson correlation coefficient (*r*), mean absolute error (MAE), root mean squared error (RMSE), standard deviation (SD), and Spearman rank correlation coefficient (*ρ*).

The concordance index measures the agreement between predicted and experimentally observed affinity rankings. It is defined as

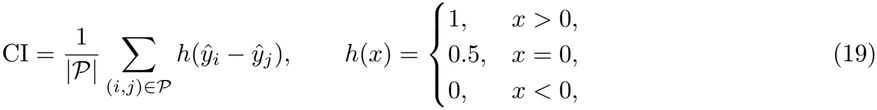

where *P* = {(*i, j*) | *y*_*i*_ *> y*_*j*_} is the set of comparable pairs, and *y*_*i*_ and 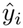 denote the experimental and predicted affinities, respectively. A higher CI indicates better ranking agreement.

Pearson’s correlation coefficient evaluates the linear relationship between predicted and experimental affinities:

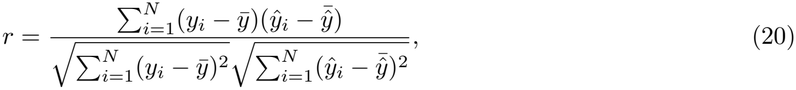

where 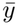 and 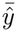 are the respective mean values.

MAE and RMSE measure prediction errors and are calculated as

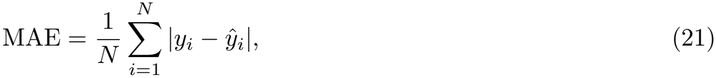

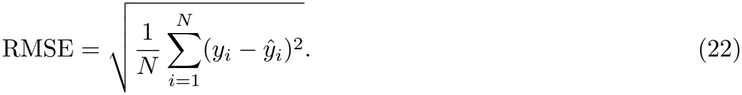

Spearman’s rank correlation coefficient measures the monotonic relationship between experimental and predicted affinities. It is calculated as the Pearson correlation coefficient of their ranks:

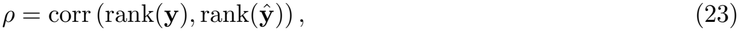

where tied values are assigned average ranks.

The standard deviation (SD) measures residual dispersion after linear regression of experimental affinities against predicted values:

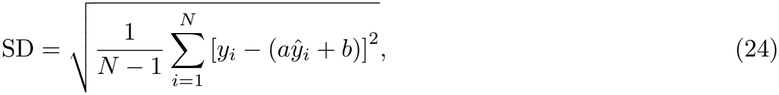

where *a* and *b* are the slope and intercept of the fitted regression line.

Higher CI, Pearson *r*, and Spearman *ρ* indicate stronger ranking or correlation performance, whereas lower MAE, RMSE, and SD indicate smaller prediction errors or residual dispersion. All metrics were evaluated independently for each random seed and reported as mean ± standard deviation over three runs.

## 3 Results and Discussion

### 3.1 Comparison with Benchmark Models

We compared the predictive performance of CGLR-PLA with nine baseline configurations across three benchmark datasets, as summarized in Table 1.

**Table 1:** Performance comparison of CGLR-PLA and baseline models on CASF-2016, CASF-2013, and CSAR-HiQ.

| **CASF-2016 (***n* = 285**)** |  |  |  |  |  |  |
| Model | CI (↑) | Pearson *r* (↑) | MAE (↓) | RMSE (↓) | SD (↓) | Spearman *ρ* (↑) |
|---|---|---|---|---|---|---|
| GraphDTA GAT | 0.7222±0.0106 | 0.6479±0.0248 | 1.5097±0.0353 | 1.9146±0.0617 | 1.6553±0.0456 | 0.6172±0.0274 |
| GCN | 0.7594±0.0119 | 0.7178±0.0201 | 1.1939±0.0378 | 1.5424±0.0423 | 1.5131±0.0444 | 0.7027±0.0292 |
| GIN | 0.7591±0.0092 | 0.7148±0.0228 | 1.1682±0.0207 | 1.5334±0.0413 | 1.5194±0.0509 | 0.6996±0.0209 |
| GAT_GCN | 0.7595±0.0089 | 0.7105±0.0237 | 1.1734±0.0311 | 1.5567±0.0738 | 1.5289±0.0523 | 0.7013±0.0236 |
| DeepGLSTM | 0.7595±0.0076 | 0.7181±0.0143 | 1.2114±0.0243 | 1.5596±0.0286 | 1.5128±0.0317 | 0.7033±0.0166 |
| IGN | 0.7782±0.0024 | 0.7683±0.0113 | 1.1316±0.0210 | 1.4673±0.0324 | 1.3914±0.0293 | 0.7591±0.0028 |
| GIGN | 0.8052±0.0065 | 0.8065±0.0097 | 1.0357±0.0165 | 1.2929±0.0284 | 1.2852±0.0285 | 0.8104±0.0122 |
| MMPD-DTA | 0.7566±0.0104 | 0.7085±0.0262 | 1.2288±0.0392 | 1.5349±0.0581 | 1.5330±0.0585 | 0.7036±0.0245 |
| PRGNet | 0.7829±0.0261 | 0.7634±0.0481 | 1.0809±0.1159 | 1.3988±0.1234 | 1.3982±0.1238 | 0.7473±0.0532 |
| CGLR-PLA(ours) | **0.8095±0.0019** | **0.8161±0.0022** | **1.0300±0.0358** | **1.2881±0.0292** | **1.2565±0.0069** | **0.8116±0.0005** |
| **CASF-2013 (***n* = 195**)** |  |  |  |  |  |  |
| Model | CI (↑) | Pearson *r* (↑) | MAE (↓) | RMSE (↓) | SD (↓) | Spearman *ρ* (↑) |
| GraphDTA GAT | 0.7077±0.0008 | 0.6032±0.0036 | 1.5053±0.0066 | 1.9255±0.0109 | 1.7953±0.0061 | 0.5772±0.0031 |
| GCN | 0.7519±0.0059 | 0.6979±0.0121 | 1.2761±0.0293 | 1.6281±0.0333 | 1.6118±0.0267 | 0.6846±0.0110 |
| GIN | 0.7342±0.0076 | 0.6795±0.0153 | 1.3044±0.0421 | 1.6509±0.0319 | 1.6510±0.0315 | 0.6370±0.0170 |
| GAT_GCN | 0.7643±0.0040 | 0.7326±0.0051 | 1.2304±0.0164 | 1.5578±0.0256 | 1.5320±0.0124 | 0.7114±0.0108 |
| DeepGLSTM | 0.7529±0.0009 | 0.7059±0.0054 | 1.2803±0.0038 | 1.6076±0.0111 | 1.5942±0.0121 | 0.6851±0.0050 |
| IGN | 0.7535±0.0103 | 0.7098±0.0208 | 1.2644±0.0203 | 1.6164±0.0688 | 1.5845±0.0465 | 0.6815±0.0324 |
| GIGN | 0.7603±0.0129 | 0.7327±0.0220 | 1.2408±0.0485 | 1.5689±0.0575 | 1.5306±0.0534 | 0.7223±0.0262 |
| MMPD-DTA | 0.7321±0.0093 | 0.6604±0.0219 | 1.3720±0.0455 | 1.6864±0.0432 | 1.6893±0.0430 | 0.6502±0.0193 |
| PRGNet | 0.7203±0.0145 | 0.6346±0.0187 | 1.3917±0.1290 | 1.7901±0.0899 | 1.7391±0.0341 | 0.6046±0.0318 |
| CGLR-PLA(ours) | **0.7686±0.0054** | **0.7341±0.0083** | **1.2127±0.0408** | **1.5402±0.0302** | **1.5282±0.0204** | **0.7275±0.0103** |
| **CSAR-HiQ (***n* = 88**)** |  |  |  |  |  |  |
| Model | CI (↑) | Pearson *r* (↑) | MAE (↓) | RMSE (↓) | SD (↓) | Spearman *ρ* (↑) |
| GraphDTA GAT | 0.7163±0.0042 | 0.6518±0.0145 | 1.2799±0.0455 | 1.6744±0.0368 | 1.6724±0.0276 | 0.5777±0.0141 |
| GCN | 0.7491±0.0043 | 0.7135±0.0127 | 1.2229±0.0241 | 1.5532±0.0284 | 1.5450±0.0289 | 0.6775±0.0160 |
| GIN | 0.7485±0.0238 | 0.7137±0.0180 | 1.1859±0.0495 | 1.5477±0.0326 | 1.5442±0.0399 | 0.6692±0.0476 |
| GAT_GCN | 0.7363±0.0099 | 0.6821±0.0391 | 1.2446±0.0580 | 1.6323±0.1088 | 1.6100±0.0785 | 0.6436±0.0266 |
| DeepGLSTM | 0.7513±0.0139 | 0.7238±0.0280 | **1.1649±0.0360** | 1.5176±0.0656 | 1.5201±0.0659 | 0.6793±0.0354 |
| IGN | 0.7292±0.0321 | 0.7059±0.0681 | 1.2230±0.0683 | 1.5996±0.0835 | 1.5531±0.1427 | 0.6698±0.0747 |
| GIGN | 0.7656±0.0160 | 0.7431±0.0295 | 1.1690±0.0444 | 1.5279±0.0760 | 1.4740±0.0706 | 0.7361±0.0324 |
| MMPD-DTA | 0.7406±0.0437 | 0.6665±0.0737 | 1.1805±0.1381 | 1.6484±0.1504 | 1.6349±0.1402 | 0.6311±0.1054 |
| PRGNet | 0.7610±0.0218 | 0.7136±0.0433 | 1.2065±0.1464 | 1.5454±0.1115 | 1.5413±0.0941 | 0.7109±0.0400 |
| CGLR-PLA(ours) | **0.7696±0.0151** | **0.7525±0.0286** | 1.1953±0.0517 | **1.5112±0.0737** | **1.4505±0.0723** | **0.7390±0.0318** |

*Note:* ↑ indicates higher is better, whereas ↓ indicates lower is better. Values are reported as mean ± standard deviation over three runs, with the best mean values highlighted in bold.

CGLR-PLA achieved the best mean performance in 17 of the 18 metric–dataset combinations, including the lowest RMSE and the highest CI, Pearson correlation, and Spearman correlation across all three benchmarks. On CASF-2016, CGLR-PLA achieved an RMSE of 1.2881 and a CI of 0.8095, compared with 1.2929 and 0.8052 for GIGN, the strongest competing model on this dataset. On CASF-2013, GraphDTA GAT–GCN was the strongest baseline in terms of RMSE and CI, and CGLR-PLA obtained lower RMSE (1.5402 versus 1.5578) and higher CI (0.7686 versus 0.7643). On CSAR-HiQ, CGLR-PLA obtained the lowest RMSE and the highest correlation and ranking metrics.

Figure 3 illustrates the relationship between predicted and experimental binding affinities. Across all three benchmarks, predicted affinities correlated significantly with experimental measurements (*p <* 0.001), with CASF-2016 showing the tightest alignment along the regression line and CASF-2013 and CSAR-HiQ exhibiting moderate dispersion reflecting their broader target diversity and out-of-distribution characteristics.

**Figure 3:**
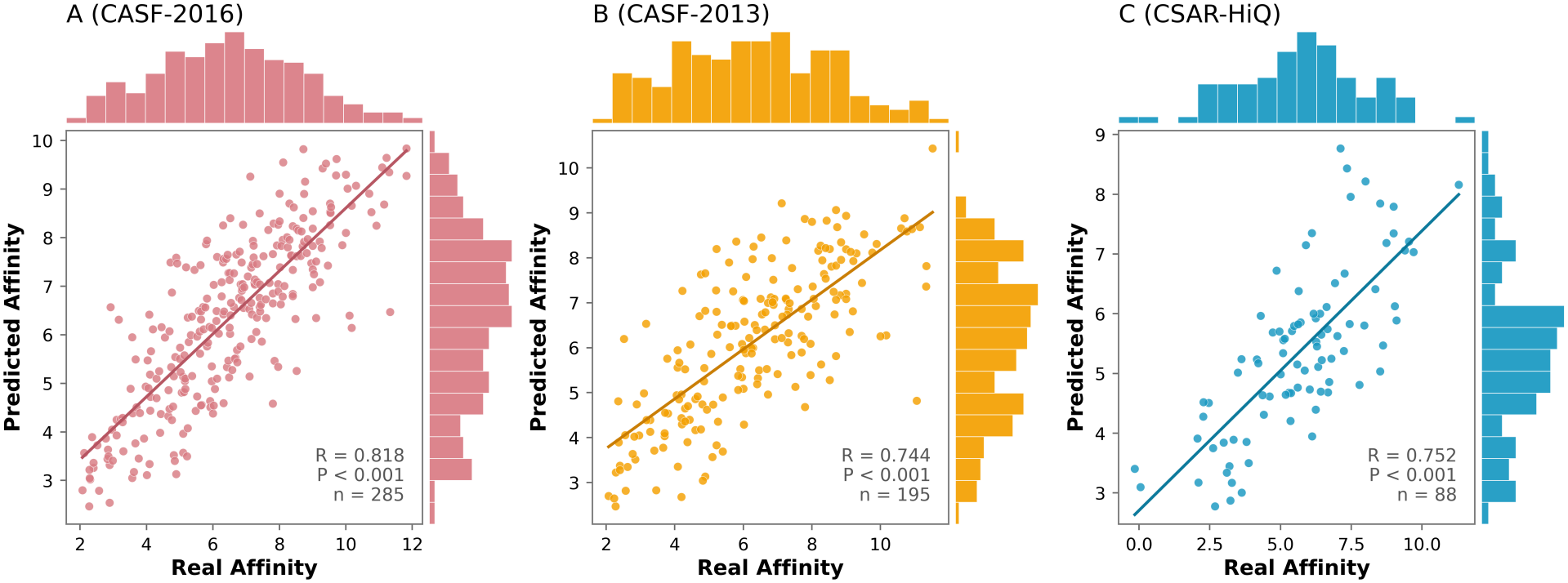
Comparison of predicted and experimental binding affinities across three benchmark datasets. Scatter plots show the relationships between experimental and predicted binding affinities from a representative run (best validation checkpoint) for (a) CASF-2016, (b) CASF-2013, and (c) CSAR-HiQ. Each point represents an individual protein–ligand complex. Solid lines indicate fitted linear regression relationships. Marginal histograms show the distributions of experimental affinities (top) and predicted affinities (right). Pearson correlation coefficients (*r*) and their associated *p*-values are annotated in each panel.

### 3.2 Ablation Studies

We conducted three groups of ablation experiments to examine the contributions of interaction graph construction, graph encoding, and decoupled readout. The graph construction experiments evaluated chemistry-informed degree allocation, neighbor selection, and chemical edge descriptors. The encoder experiments compared alternative graph neural networks, while the readout experiments examined molecular pooling and contact-level aggregation.

All variants were evaluated on CASF-2016, CASF-2013, and CSAR-HiQ under the same training and evaluation protocols. RMSE and CI were used to summarize prediction accuracy and affinity ranking, respectively. The results are shown in Figures 4 and 5, with complete evaluation metrics provided in Supporting Information Tables S10–S12.

**Figure 4:**
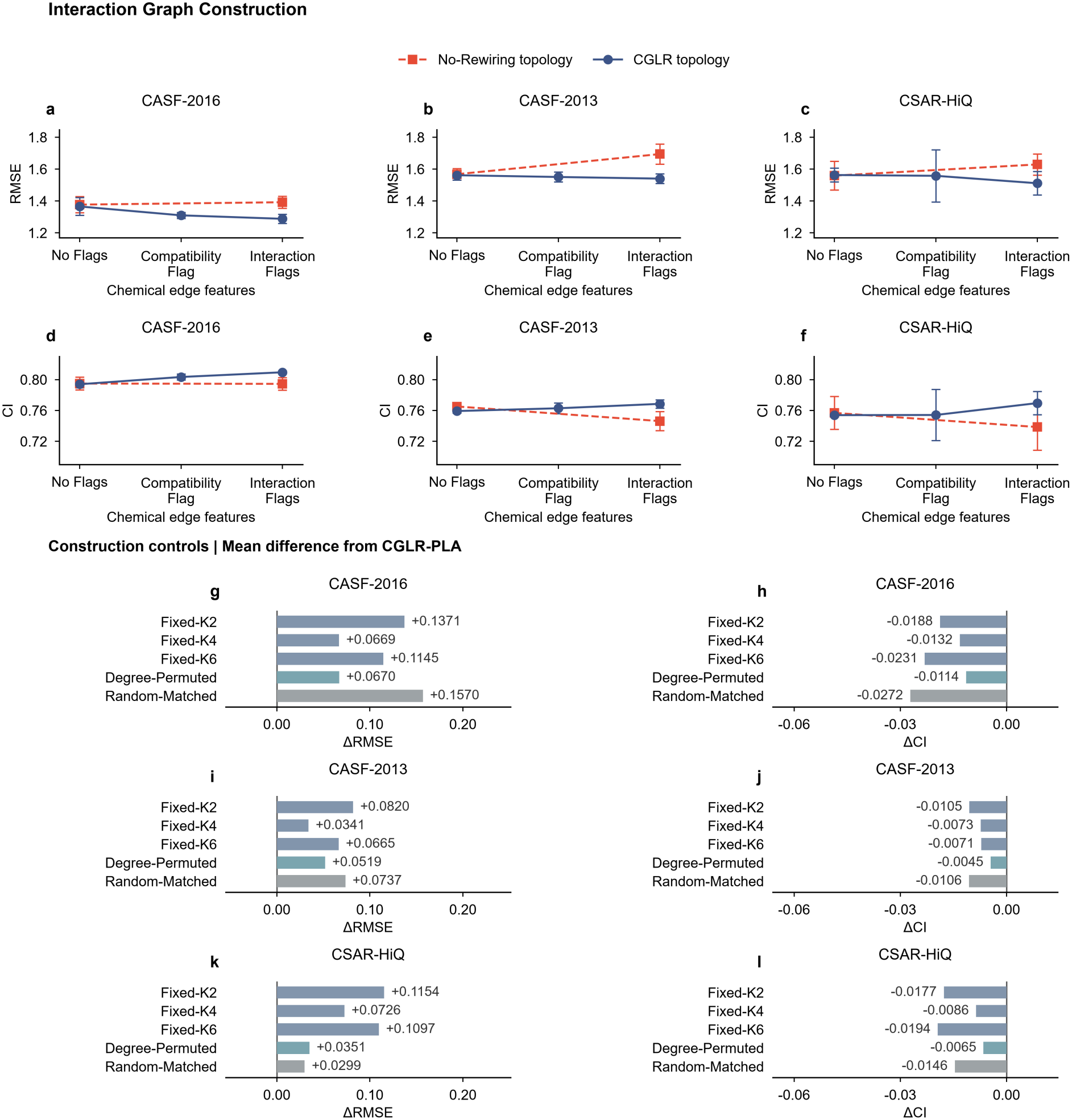
Effect of interaction graph construction on binding affinity prediction. (a–c) Root mean squared error (RMSE) and (d–f) concordance index (CI) for No-Rewiring and CGLR under different chemical edge feature configurations on CASF-2016, CASF-2013, and CSAR-HiQ, respectively. No Flags removes the five chemical interaction descriptors; Compatibility Flag indicates whether a selected contact satisfies at least one predefined chemical interaction criterion; and Interaction Flags retains all five interaction-specific indicators. Geometric edge features are retained in all configurations. Compatibility Flag is evaluated only under CGLR. Points represent means across three independent training runs, and error bars indicate standard deviations. (g–l) Changes in RMSE and CI relative to full CGLR with Interaction Flags for Fixed-K, Degree-Permuted, and Random-Matched contact allocation controls. Panels (g,h), (i,j), and (k,l) correspond to CASF-2016, CASF-2013, and CSAR-HiQ, respectively. Differences were calculated as Δ = Metric_variant_ − Metric_CGLR_. Positive ΔRMSE and negative ΔCI indicate inferior predictive performance.

**Figure 5:**
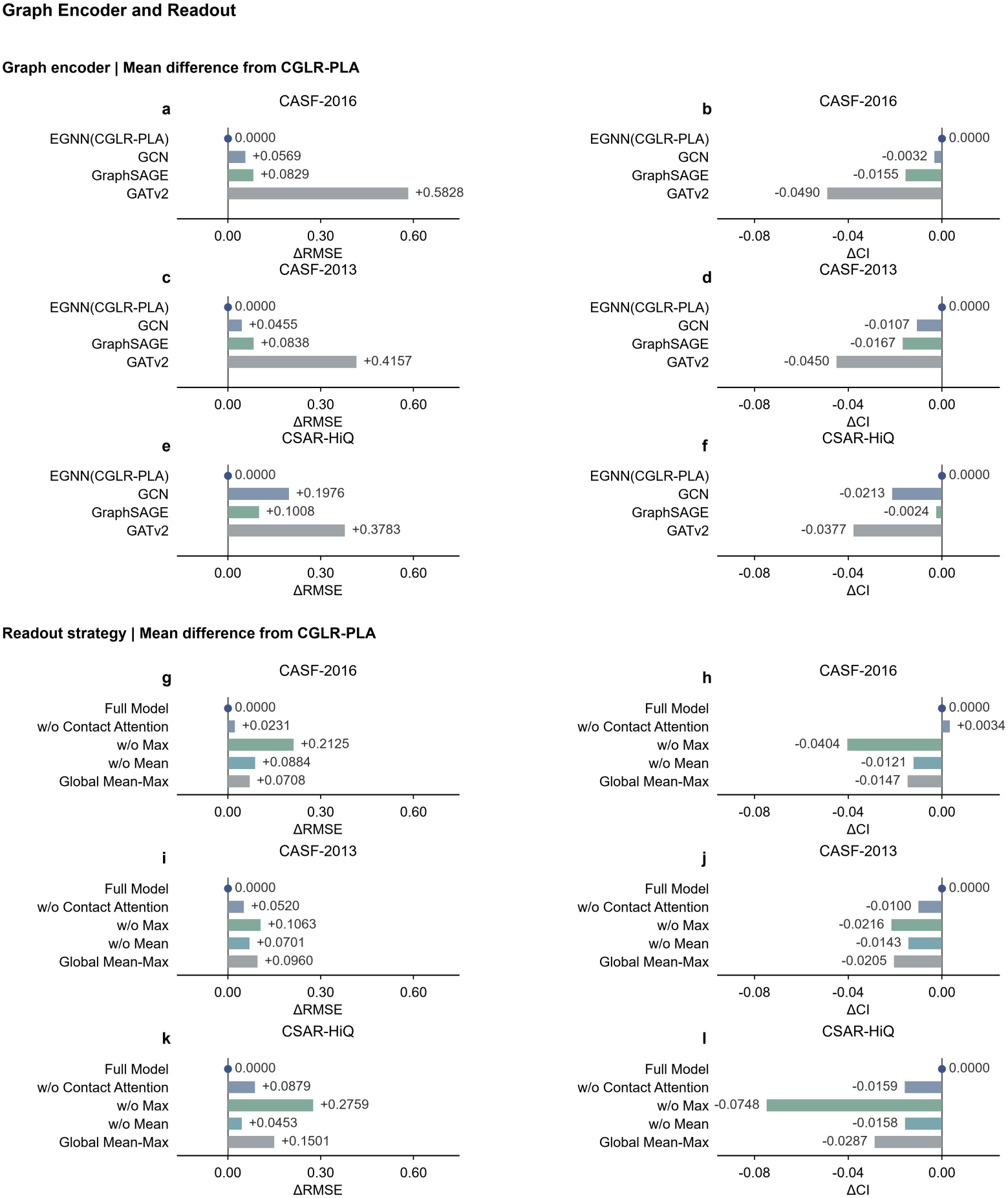
Effects of graph encoder and readout strategy on binding affinity prediction. (a–f) Changes in RMSE and CI obtained by replacing EGNN with GCN, GraphSAGE, or GATv2. (g–l) Changes in RMSE and CI following the removal of contact attention, max pooling, or mean pooling, or the replacement of the separated readout with global mean–max pooling. Results are shown for CASF-2016, CASF-2013, and CSAR-HiQ. All differences were calculated relative to the full CGLR-PLA configuration as Δ = Metric_variant_ − Metric_Full_. Positive ΔRMSE and negative ΔCI indicate worse performance. Bars represent differences between mean values from three independent training runs.

#### 3.2.1 Effect of Interaction Graph Construction

We first examined how intermolecular topology and chemical edge descriptors jointly affect binding affinity prediction. Two graph constructions were compared: the original chemistry-defined reference topology (No-Rewiring) and CGLR. Both were evaluated with chemical interaction descriptors removed (No Flags) or retained (Interaction Flags). Under CGLR, an additional Compatibility Flag configuration replaced the five interaction descriptors with a single binary indicator of chemical compatibility. Fixed-K, Degree-Permuted, and Random-Matched controls were also evaluated to examine alternative contact allocation strategies (Figure 4).

The predictive contribution of chemical edge descriptors depended on the underlying intermolecular topology. Under No-Rewiring, incorporating the five interaction flags increased RMSE across all three benchmarks, whereas the same descriptors reduced RMSE and improved CI under CGLR (Figure 4a–f). The contrast was most pronounced on CASF-2013, where adding interaction flags increased RMSE from 1.5680 to 1.6943 under No-Rewiring but reduced it from 1.5615 to 1.5402 under CGLR. Without chemical edge descriptors, CGLR and No-Rewiring yielded comparable baseline errors, indicating that topological rewiring alone does not account for the performance gain; rather, rewiring unlocks the predictive utility of chemical interaction descriptors by providing mixed annotated and unannotated local neighborhoods.

The Compatibility Flag experiment examined whether this benefit arose primarily from binary chemical compatibility or from interaction-specific descriptors. Across all three datasets, Compatibility Flag produced mean RMSE values between those of No Flags and Interaction Flags, at 1.3099 on CASF-2016, 1.5505 on CASF-2013, and 1.5579 on CSAR-HiQ. Its contribution, however, differed by dataset. Binary compatibility recovered 71.8% and 51.7% of the RMSE improvement obtained with the full interaction flags on CASF-2016 and CASF-2013, but only 9.7% on CSAR-HiQ, where mean CI changed from 0.7540 to 0.7542 compared with 0.7696 for Interaction Flags. Thus, while binary compatibility captures coarse-grained interaction presence, fine-grained interaction-specific descriptors are indispensable for resolving energetic differences under greater structural and chemical diversity.

We next investigated whether alternative contact allocation strategies could reproduce the performance of CGLR (Figure 4g–l). Among the Fixed-K variants, *K* = 4 consistently achieved the lowest RMSE but still exceeded that of CGLR by 0.034 to 0.073 across the three benchmarks, while *K* = 2 and *K* = 6 produced larger errors. The Degree-Permuted control, which preserved the overall ligand-side degree distribution while changing its assignment to individual ligand atoms, and the Random-Matched control, which altered the selected interaction partners under matched contact budgets, both increased prediction errors as well. All construction controls also yielded lower CI than full CGLR. Predictive performance therefore depends not only on the number and distribution of intermolecular connections, but also on their assignment to specific ligand atoms and the selection of local pocket neighbors.

Taken together, the graph construction ablations indicate that intermolecular topology and chemical edge representations make interdependent contributions to affinity prediction. Chemistry-informed degree allocation and geometry-based neighbor selection jointly determine the local environments in which chemical descriptors are used. The resulting structural and chemical characteristics are examined in Section 3.3.

#### 3.2.2 Effect of Graph Encoder

To evaluate the influence of graph encoding, we replaced the EGNN encoder with GCN, GraphSAGE, or GATv2 while retaining the CGLR interaction graphs and the remaining framework components.

As shown in Figure 5a–f, EGNN achieved the lowest mean RMSE and the highest mean CI among the evaluated encoders on all three benchmarks. GCN was the closest alternative on CASF-2016 and CASF-2013, with RMSE increases below 0.06, whereas GraphSAGE was closer on CSAR-HiQ. GATv2 produced substantially larger errors, increasing RMSE by 0.38 to 0.58 across the three datasets. The remaining metrics followed the same pattern (Supporting Information Table S11). These results support the suitability of geometry-aware message passing for the constructed protein–ligand interaction graphs.

#### 3.2.3 Effect of Readout Strategy

We investigated the contributions of the readout components by removing contact attention, max pooling, or mean pooling, and by replacing the separated ligand–pocket readout with global mean–max pooling. The results are shown in Figure 5g–l, with complete metrics reported in Supporting Information Table S12.

Removing max pooling produced the largest deterioration among the evaluated readout variants, increasing RMSE by 0.11 to 0.28 and reducing CI across all three benchmarks. Removing mean pooling also increased prediction errors, although its effect was smaller. Mean and max aggregation therefore provide complementary information, with max pooling retaining strongly activated atomic features that are attenuated during averaging.

Replacing the separated molecular readout with global mean–max pooling worsened predictive performance across all three datasets, indicating that independently aggregating ligand and pocket representations is preferable to treating all complex atoms as a single pooling group.

Removing the contact-attention branch increased mean RMSE and MAE across all three benchmarks, confirming its consistent role in reducing absolute prediction error. While ranking and correlation metrics on CASF-2016 remained comparable within standard deviation, removing contact attention degraded all six evaluation metrics on the more challenging CASF-2013 and external CSAR-HiQ benchmarks, indicating that explicit contact-level weighting primarily strengthens cross-dataset generalization.

Overall, the readout ablations support separate ligand and pocket aggregation with complementary mean and max pooling, together with a contact-level representation for integrating intermolecular information.

Across the three groups of ablations, the results indicate that CGLR-PLA benefits from complementary design choices in graph construction, feature extraction, and representation aggregation. In particular, the interaction graph experiments reveal a dependence between intermolecular connectivity and chemical edge information, which motivates the following analysis of the structural consequences of CGLR.

### 3.3 Analysis of the Rewired Interaction Graphs

To characterize the structural changes introduced by CGLR, we compared the rewired interaction graphs with the corresponding chemistry-defined reference graphs. The analysis included 285 complexes from CASF-2016, 195 from CASF-2013, and 88 from the CSAR-HiQ evaluation subset. Across all complexes, CGLR preserved both the total number of intermolecular contacts and the interaction degree of every ligand heavy atom. Thus, contact reassignment changed the connected pocket atoms without altering the chemistry-derived ligand-side degree constraints or overall graph sparsity.

The chemistry-informed degree allocation produced heterogeneous intermolecular neighborhoods. Only 28.77%, 29.12%, and 33.37% of ligand heavy atoms reached the maximum degree of *k*_*i*_ = 6 on CASF-2016, CASF-2013, and CSAR-HiQ, respectively (Table 2). Furthermore, candidate pairs satisfying only the van der Waals criterion accounted for 24.15%, 26.49%, and 25.64% of chemically compatible candidates across the three datasets, respectively. This degree heterogeneity confirms that chemistry-informed allocation adapts intermolecular contact budgets to the local chemical environment of each ligand atom rather than imposing a uniform neighborhood size.

**Table 2:** Intermolecular Connectivity and Chemical Compatibility of CGLR Graphs.

| Characteristic (%) | CASF-2016 | CASF-2013 | CSAR-HiQ |
|---|---|---|---|
| Ligand-side degree saturation | 28.77 | 29.12 | 33.37 |
| vdW-only compatible candidates | 24.15 | 26.49 | 25.64 |
| Rewiring ratio | 18.23 | 20.11 | 22.52 |
| All-zero flags among CGLR contacts | 12.70 | 13.01 | 12.75 |
| All-zero flags among newly assigned contacts | 68.96 | 65.21 | 58.35 |

*Note:* The rewiring ratio is the macro-average over complexes; all other values are pooled (micro-averaged) over contacts.

Despite preserving ligand-side degrees, CGLR reassigned a substantial fraction of intermolecular contacts (Figure 6a). The mean rewiring ratios were 18.23%, 20.11%, and 22.52% on CASF-2016, CASF-2013, and CSAR-HiQ, respectively. Contact reassignment occurred in 566 of the 568 evaluated complexes, with only one complex each from CASF-2016 and CASF-2013 retaining its original connectivity. These results demonstrate that CGLR reorganizes local ligand–pocket neighborhoods while preserving the chemistry-informed interaction degrees.

**Figure 6:**
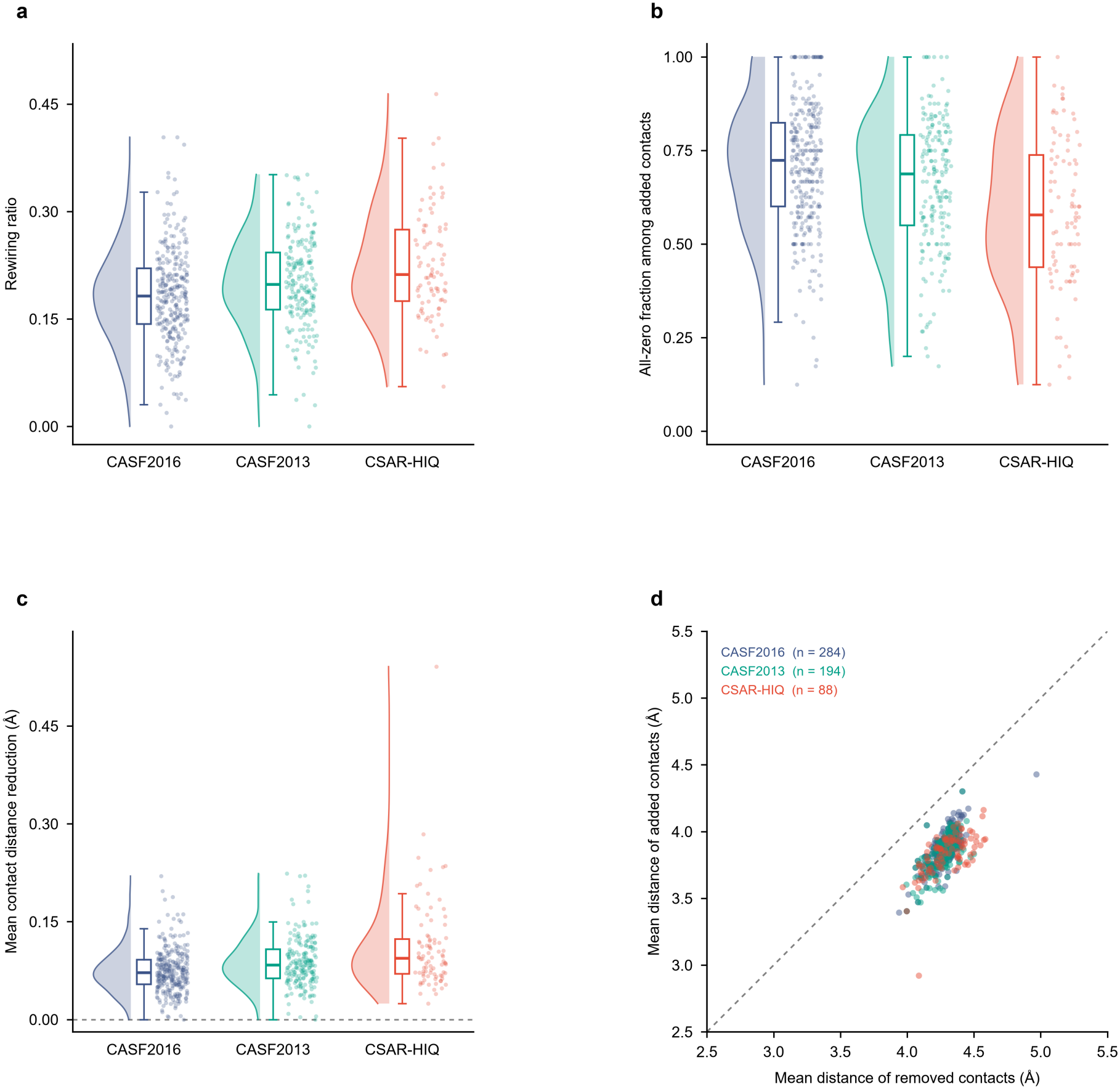
Topological and Geometric Effects of CGLR Graph. (a) Distribution of complex-level intermolecular contact rewiring ratios across CASF-2016, CASF-2013, and CSAR-HiQ. The rewiring ratio represents the fraction of original intermolecular contacts replaced by CGLR. (b) Distribution of the fraction of newly assigned contacts with all-zero chemical interaction flags in each complex. All-zero flags indicate that none of the five predefined chemical interaction criteria is satisfied. (c) Distribution of complex-level reductions in mean intermolecular contact distance, calculated as the mean distance in No-Rewiring minus that in CGLR. Positive values indicate shorter mean contact distances after rewiring. (d) Comparison of the mean distances of removed and newly assigned contacts for individual complexes. The dashed diagonal represents the identity line (*y* = *x*); points below the line indicate shorter mean distances for newly assigned contacts. Panels (a) and (c) include 285, 195, and 88 complexes, respectively. Panels (b) and (d) include 284, 194, and 88 complexes because one complex each from CASF-2016 and CASF-2013 underwent no contact reassignment.

Importantly, the reassigned contacts differed in their chemical annotation patterns. Among all CGLR intermolecular contacts, 12.70%, 13.01%, and 12.75% had all-zero chemical interaction flags on CASF-2016, CASF-2013, and CSAR-HiQ, respectively (Table 2). These contacts did not satisfy any of the five predefined chemical interaction criteria and were absent from the chemistry-defined reference graphs. More notably, all-zero chemical flags accounted for 68.96%, 65.21%, and 58.35% of newly assigned contacts, respectively. The complex-level distributions of these proportions are shown in Figure 6b. The fraction of unannotated contacts among all CGLR contacts closely matches the product of the rewiring ratio and the unannotated fraction among newly assigned contacts on all three datasets (within 0.4 percentage points). Unannotated contacts therefore originate almost entirely from reassignment, whereas the retained connections remain chemically annotated. Thus, most newly assigned contacts were geometrically selected pairs that were not recognized by the predefined chemical criteria. Although their chemical flags were zero, these contacts retained their geometric edge features and contributed to graph message passing.

We next examined the geometric consequences of contact reassignment. The mean intermolecular contact distance decreased by 0.074, 0.088, and 0.111 Å on CASF-2016, CASF-2013, and CSAR-HiQ, respectively (Figure 6c). The mean distances of removed contacts were 4.281, 4.267, and 4.304 Å, compared with 3.878, 3.841, and 3.833 Å for newly assigned contacts. The corresponding distance differences were 0.403, 0.427, and 0.472 Å. As shown in Figure 6d, newly assigned contacts had shorter mean distances than removed contacts in every complex where rewiring occurred. These changes are consistent with the geometry-based neighbor selection procedure, which favors closer pocket atoms under fixed ligand-side degree constraints.

Together, these analyses demonstrate that CGLR reorganizes intermolecular neighborhoods in both geometric and chemical terms. By separating chemistry-informed degree allocation from geometry-based neighbor selection, CGLR introduces spatially proximal contacts beyond those selected by the predefined chemical criteria, without increasing graph density. The resulting neighborhoods contain both chemically annotated contacts and geometrically selected contacts with no recognized chemical interaction flags. This distinction provides structural context for the topology-dependent predictive utility of chemical edge descriptors observed in Section 3.2.1. A representative example of local contact reassignment is presented in the following section.

### 3.4 Visualization of Interaction Rewiring

To illustrate the local connectivity changes introduced by CGLR, we examined the protein–ligand complex 4CIW from the CASF-2016 dataset. Figure 7a shows the binding-pocket environment, with the ligand positioned among the surrounding protein residues. The interaction graphs before and after CGLR rewiring shared identical atomic coordinates, allowing differences in intermolecular connectivity to be examined without changes in molecular conformation.

**Figure 7:**
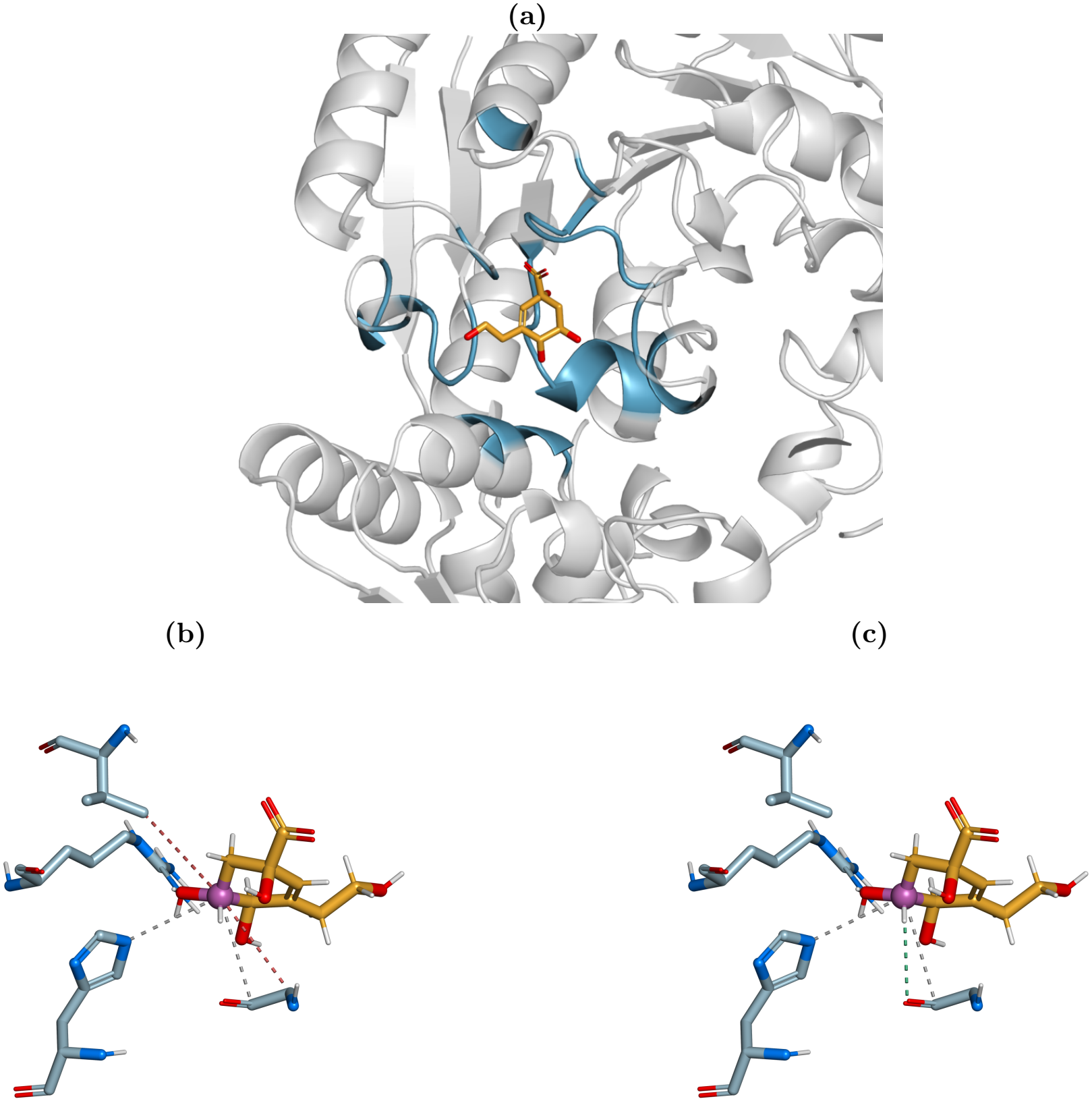
Visualization of local interaction rewiring in the 4CIW complex. (a) Binding-pocket environment of 4CIW. The surrounding protein is shown as a gray cartoon, the pocket-associated regions are highlighted in cyan, and the ligand is represented as orange sticks. (b) Local interaction graph before rewiring, showing the contacts involving ligand node L402. Retained contacts are shown as gray dashed lines, while contacts removed during rewiring are shown in red. (c) Corresponding interaction graph after rewiring by CGLR, displayed using identical atomic coordinates and the same viewing angle. Retained contacts are shown in gray, and newly assigned contacts are shown in green. L402 is highlighted in purple in panels (b) and (c). The interaction degree of L402 remains four, with two contacts retained and two reassigned. Dashed lines denote the selected intermolecular graph edges.

Both before and after rewiring, the interaction graph contained 75 intermolecular contacts, and all ligand-side interaction degrees were preserved. Of these contacts, 59 were retained, while 16 were removed and 16 were newly assigned, corresponding to a rewiring ratio of 21.33%. The mean contact distance decreased from 3.688 to 3.606 Å. The removed contacts had a mean distance of 4.255 Å, compared with 3.870 Å for the newly assigned contacts, consistent with the geometric trends observed across the evaluation datasets in Section 3.3.

A closer comparison was performed around ligand graph node L402 (Figure 7b,c). Before rewiring, this atom was connected to four pocket atoms, two of which were retained after rewiring. CGLR reassigned the remaining two connections to different pocket atoms while maintaining the interaction degree at four. The mean distance of the two removed contacts was 4.403 Å, whereas that of the two newly assigned contacts was 3.892 Å. This example illustrates how CGLR modifies local ligand–pocket connectivity under fixed ligand-side degree constraints, without altering the underlying atomic coordinates.

## 4 Conclusion

In this study, we developed CGLR-PLA, a structure-based framework for protein–ligand binding affinity prediction that integrates chemistry-guided local rewiring (CGLR), geometry-aware graph encoding, and decoupled molecular and interaction readout. CGLR combines chemistry-informed degree allocation with geometry-based neighbor selection to construct intermolecular interaction graphs, while the geometry-aware encoder and decoupled readout integrate molecular and interaction-level information for affinity prediction.

Across CASF-2016, CASF-2013, and the CSAR-HiQ subset, CGLR-PLA performed favorably against the evaluated baseline models in both predictive accuracy and affinity ranking. Ablation studies demonstrated the contributions of graph construction, geometry-aware encoding, and decoupled readout. Among these, the interaction between intermolecular topology and chemical edge information was the most consistent: chemical edge descriptors reduced prediction errors under CGLR but increased them under the original chemistry-defined topology. A single binary compatibility indicator recovered part of this improvement, while the interaction-specific descriptors provided further gains whose magnitude varied across datasets. Structural analyses confirmed that CGLR reassigned intermolecular contacts while preserving ligand-side degrees, incorporating both chemically annotated and unannotated contacts, which provides a structural basis for this topology-dependent behavior. These findings highlight the importance of jointly considering intermolecular connectivity and chemical edge representations in binding affinity prediction.

Despite these advances, several aspects of CGLR-PLA offer opportunities for further development. Future work will extend CGLR-PLA along two primary directions. First, integrating predicted binding poses from molecular docking or protein–ligand co-folding models would broaden its applicability to targets lacking experimentally resolved complex structures. Second, enriching the discrete chemical interaction flags with continuous physicochemical descriptors and explicit solvent-mediated terms may further improve affinity estimation across diverse binding environments.

## 5 Data Availability

The datasets and source code are available online at https://github.com/Jason88-88/CGLR-PLA.

## Supporting Information

Chemical reference graph construction; atomic node and edge feature definitions; model architecture and training hyperparameters; implementation settings for baseline models; and complete ablation results (Tables S1–S12).

