## Supplementary Documents for "CGLR-PLA: Chemistry-Guided Local Rewiring and Geometry-Aware Interaction Representation for Protein–Ligand Binding Affinity Prediction"

[*]Corresponding author: ding.jingzhuo.226@s.kyushu-u.ac.jp


#### Table of Contents



| | |
|---|---|
| **1 Supplementary Methods** | **S2** |
| 1.1 Chemical reference graph construction | S2 |
| **2 Supplementary Tables** | **S2** |
| Table S1. Definition of atomic node features | S2 |
| Table S2. Edge features and chemical interaction criteria | S3 |
| Table S3. Model architecture and training hyperparameters | S4 |
| Table S4. Implementation details of GraphDTA | S5 |
| Table S5. Implementation details of DeepGLSTM | S6 |
| Table S6. Implementation details of IGN | S6 |
| Table S7. Implementation details of GIGN | S7 |
| Table S8. Implementation details of MMPD-DTA | S7 |
| Table S9. Implementation details of PRGNet | S8 |
| Table S10. Complete results of interaction graph construction ablations | S9 |
| Table S11. Complete results of graph encoder ablations | S10 |
| Table S12. Complete results of readout ablations | S10 |

### 1 Supplementary Methods

#### 1.1 Chemical reference graph construction

For each ligand heavy atom, pocket heavy atoms within 5.0 Å were collected as spatial candidates. Each candidate pair was evaluated using the five chemical interaction criteria defined in criteria defined in Table S2. Only candidates satisfying at least one criterion were eligible for the chemical reference graph.

Candidates were assigned priorities of 5, 4, 3, 2, and 1 for salt-bridge, hydrogen-bond, aromatic, hydrophobic, and van der Waals contact candidates, respectively. When multiple criteria were satisfied, the highest applicable priority was used for ranking, while all chemical flags were retained in the edge representation.

Eligible candidates were sorted by decreasing priority and then increasing interatomic distance. Exact ties retained the original candidate-list order. For each ligand atom, the first $k_i = \min(K, N_i^{\mathrm{chem}})$ candidates were retained, where $K = 6$ and $N_i^{\mathrm{chem}}$ denotes the number of chemically compatible candidates. No intermolecular edge was assigned when $N_i^{\mathrm{chem}} = 0$.

The resulting reference neighbor sets defined the No-Rewiring interaction topology and the ligand-side degrees preserved by CGLR.

### 2 Supplementary Tables

Table S1: Definition of atomic node features.

| **Feature type** | **Type values** | **Dimensions** |
| --- | --- | --- |
| Atom type | C, N, O, S, F, Si, P, Cl, Br, I, B, He, Li, Be, Ne, Na, Mg, Al, K, Ca, Sc, Ti, V, Cr, Mn, Fe, Co, Ni, Cu, Zn, Ga, Ge, As, Se, Kr, Rb, Sr, Y, Zr, Nb, Mo, Tc, Ru, Rh | 44 |
| Implicit valence | 0, 1, 2, 3, 4, 5, 6, 7, 8, 9, 10 | 11 |
| Chiral tag | Unspecified, tetrahedral CW, tetrahedral CCW, other, unknown | 5 |
| Degree | 0, 1, 2, 3, 4, 5, 6, 7, 8, 9, 10 | 11 |
| Formal charge | −5, −4, −3, −2, −1, 0, 1, 2, 3, 4, 5, 6 | 12 |
| Number of hydrogens | 0, 1, 2, 3, 4, 5, 6, 7, 8, 9, 10 | 11 |
| Number of radical electrons | 0, 1, 2, 3, 4, 5 | 6 |
| Hybridization | SP, SP2, SP3, SP3D, SP3D2, unknown | 6 |
| Aromaticity | 0, 1 | 1 |
| Ring membership | 0, 1 for ligand atoms; fixed to 0 for pocket atoms | 1 |
| **Total** | | **108** |

*Note:* Categorical properties are one-hot encoded, whereas aromaticity and ring membership are scalar binary features. Chirality and hybridization contain an explicit unknown category. Unlisted atom symbols and out-of-range or unavailable numerical categorical values yield all-zero subvectors. Ring membership is evaluated for ligand atoms and fixed to 0 for pocket atoms.

Table S2: Edge features and chemical interaction criteria.

**A. Edge feature representation**

| Feature type | Encoding / values | Dimensions |
| --- | --- | --- |
| Interatomic distance | Gaussian RBF with 16 uniformly spaced centers from 0 to 5 Å and $\sigma = 0.5$ Å | 16 |
| Chemical interaction flags | Binary flags in the order: hydrogen-bond candidate, hydrophobic contact, salt-bridge candidate, aromatic contact candidate, van der Waals contact | 5 |
| Edge category | One-hot encoding: pocket-internal $(1, 0, 0)$; ligand-internal $(0, 1, 0)$; pocket–ligand $(0, 0, 1)$ | 3 |
| **Total** | | **24** |

**B. Chemical interaction criteria**

| Descriptor | Chemical criterion | Distance criterion |
| --- | --- | --- |
| Hydrogen-bond candidate | One atom satisfies the donor rule $D$ and the other satisfies the acceptor rule $A$, in either direction | $d_{ij} \leq 3.8$ Å |
| Hydrophobic contact | Both atoms are carbon and have zero charge sign | $d_{ij} \leq 4.5$ Å |
| Salt-bridge candidate | Opposite charge signs, $q(l_i)q(p_j) < 0$ | $d_{ij} \leq 5.0$ Å |
| Aromatic contact candidate | Both atoms satisfy the component-specific aromaticity rules | $d_{ij} \leq 5.0$ Å |
| Van der Waals contact | None of the preceding four descriptors is present | $d_{ij} \leq r_i^{\mathrm{vdW}} + r_j^{\mathrm{vdW}} + 0.5$ Å |

*Notes:* $d_{ij}$ is the Euclidean interatomic distance. The distance encoding is $\phi_m(d) = \exp[-(d - \mu_m)^2/(2\sigma^2)]$, with $\mu_m = (5m/15)$ Å for $m = 0, \ldots, 15$.

Intermolecular candidates are restricted to heavy-atom pairs within 5.0 Å. The donor rule $D$ accepts N, O, or S with $q \geq 0$; the acceptor rule $A$ accepts N, O, or S with $q \leq 0$.

Here $q$ is the charge sign obtained from the ligand formal charge or from pocket residue/atom-name rules with a formal-charge fallback.

Ligand aromaticity uses the RDKit atom flag; pocket aromaticity uses residue-specific atom-name lists. These are approximate atom-level criteria, without hydrogen-bond angle or ring-orientation constraints.

The first four descriptors can coexist; the van der Waals flag is assigned only when all four are zero.

All five chemical flags are zero for intramolecular edges. Selected CGLR contacts with no assigned chemical descriptor remain in the graph with an all-zero chemical subvector.

Table S3: Model architecture and training hyperparameters.

| **Parameter** | **Setting** |
| --- | --- |
| Input projection | $108 \rightarrow 256$; SiLU; LayerNorm |
| Hidden dimension | 256 |
| Message-passing layers | 3 |
| Message MLP | $537 \rightarrow 256 \rightarrow 256$ |
| Node-update MLP | $512 \rightarrow 256 \rightarrow 256$ |
| Contact MLP | $1048 \rightarrow 256 \rightarrow 256$ |
| Contact attention | $256 \rightarrow 128 \rightarrow 1$; Tanh; softmax |
| Readout fusion MLP | $1280 \rightarrow 512 \rightarrow 256$ |
| Regression MLP | $256 \rightarrow 512 \rightarrow 256 \rightarrow 1$ |
| Encoder/readout dropout | 0.1 |
| Regression dropout | 0.2 |
| Optimizer | AdamW |
| Loss function | Mean squared error (MSE) |
| Batch size | 32 |
| Initial learning rate | $7 \times 10^{-5}$ |
| Weight decay | $1 \times 10^{-5}$ |
| Maximum epochs | 500 |
| Early stopping | Patience of 20 epochs; minimum improvement $10^{-6}$ |
| Random seed | 42,3047,114514 |

Table S4: Implementation details of GraphDTA.

| **Parameter** | **Setting** |
| --- | --- |
| **Shared settings** | |
| Batch size | 512 |
| Learning rate | $5 \times 10^{-4}$ |
| Optimizer | Adam |
| Loss function | MSE |
| Maximum epochs | 1000 |
| Atomic node feature dimension | 78 |
| Drug/protein branch output dimension | 128 |
| Dropout | 0.2 |
| **GraphDTA–GAT** | |
| Number of GAT layers | 2 |
| Attention heads | 10, 1 |
| Pooling | Global max pooling |
| Activation | ELU and ReLU |
| **GraphDTA–GCN** | |
| Number of GCN layers | 3 |
| GCN output dimensions | 78, 156, 312 |
| Pooling | Global max pooling |
| Activation | ReLU |
| **GraphDTA–GIN** | |
| Number of GIN layers | 5 |
| GIN hidden dimension | 32 |
| Pooling | Global sum pooling |
| Activation | ReLU |
| **GraphDTA–GAT–GCN** | |
| Graph convolution layers | 1 GAT layer followed by 1 GCN layer |
| GAT attention heads | 10 |
| Pooling | Concatenated global max and mean pooling |
| Activation | ReLU |

Table S5: Implementation details of DeepGLSTM.

| **Parameter** | **Setting** |
| --- | --- |
| Batch size | 128 |
| Learning rate | $5 \times 10^{-4}$ |
| Optimizer | Adam |
| Loss function | MSE |
| Maximum epochs | 1000 |
| Atomic node feature dimension | 78 |
| GCN branch depths | 3, 2, and 1 for adjacency orders 1, 2, and 3 |
| GCN output dimensions | 78, 156, 312 |
| Protein encoder | 1-layer bidirectional LSTM |
| LSTM hidden dimension | 128 per direction |
| Drug/protein branch output dimension | 128 |
| Pooling | Global max pooling |
| Activation | ReLU |
| Dropout | 0.2 |

Table S6: Implementation details of IGN.

| **Parameter** | **Setting** |
| --- | --- |
| Batch size | 128 |
| Learning rate | $10^{-3.5} \approx 3.16 \times 10^{-4}$ |
| Optimizer | Adam |
| Loss function | MSE |
| Maximum epochs | 5000 |
| Early-stopping patience | 50 epochs |
| Atomic node feature dimension | 94 |
| Covalent edge feature dimension | 21 |
| Intramolecular message-passing layers | 3 |
| Intermolecular interaction layers | 1 |
| Intramolecular hidden dimension | 256 |
| Intermolecular hidden dimension | 200 |
| Prediction MLP hidden dimension | 200 |
| Prediction MLP hidden layers | 2 |
| Readout | Learned weighted sum over interaction edges |
| Dropout | 0.25 |

Table S7: Implementation details of GIGN.

| **Parameter** | **Setting** |
| --- | --- |
| Batch size | 128 |
| Learning rate | $5 \times 10^{-4}$ |
| Optimizer | Adam |
| Weight decay | $10^{-6}$ |
| Loss function | MSE |
| Maximum epochs | 800 |
| Early-stopping threshold | 100 epochs |
| Input projection | $35 \rightarrow 256$ |
| Hidden dimension | 256 |
| Number of heterogeneous interaction layers | 3 |
| Pooling | Global sum pooling |
| Activation | SiLU and LeakyReLU |
| Dropout | 0.1 |

Table S8: Implementation details of MMPD-DTA.

| **Parameter** | **Setting** |
| --- | --- |
| Batch size | 64 |
| Learning rate | $10^{-3}$ (AdamW default) |
| Optimizer | AdamW |
| Loss function | MSE with sum reduction |
| Maximum epochs | 140 |
| Atomic node feature dimension | 108 |
| Ligand GIN layers | 4 |
| Ligand GIN hidden dimension | 96 |
| Complex GraphSAGE layers | 3 |
| Complex GraphSAGE hidden dimension | 98 |
| Graph branch output dimension | 120 |
| Transformer layers | 2 |
| Transformer attention heads | 2 |
| Transformer hidden dimension | 60 |
| Transformer feed-forward dimension | 256 |
| Graph pooling | Global sum pooling |
| Prediction MLP | $300 \rightarrow 512 \rightarrow 256 \rightarrow 1$ |
| Activation | ReLU and PReLU |
| Dropout | 0.1 |

Table S9: Implementation details of PRGNet.

| **Parameter** | **Setting** |
| --- | --- |
| Batch size | 32 |
| Initial learning rate | $5 \times 10^{-4}$ |
| Optimizer | Adam |
| Weight decay | $10^{-5}$ |
| Loss function | MSE |
| Maximum epochs | 1000 |
| Early-stopping patience | 60 epochs |
| Early-stopping metric | Validation RMSE |
| Learning-rate scheduler | ReduceLROnPlateau |
| Scheduler factor / patience | 0.5 / 50 epochs |
| Minimum learning rate | $10^{-7}$ |
| Projected node/edge feature dimension | 128 / 128 |
| Hidden dimension | 128 |
| Number of GCN layers | 3 |
| Number of GATv2 layers | 1 |
| GATv2 attention heads | 1 |
| Pooling | Global sum pooling in both graph branches |
| Global-feature MLP | $d_{\text{global}} \rightarrow 128 \rightarrow 64$ |
| Graph-feature fusion MLP | $256 \rightarrow 256 \rightarrow 128$ |
| Prediction MLP | $192 \rightarrow 128 \rightarrow 64 \rightarrow 1$ |
| Activation | ReLU |
| Dropout | 0.1 |
| Gradient clipping norm | 1.0 |
| Train–validation split seed | 42 |

Table S10: Complete results of interaction graph construction ablations.

| Variant | CI ↑ | Pearson $r$ ↑ | MAE ↓ | RMSE ↓ | SD ↓ | Spearman $\rho$ ↑ |
|---|---|---|---|---|---|---|
| **CASF-2016** | | | | | | |
| CGLR-PLA (Full) | **0.8095 ± 0.0019** | **0.8161 ± 0.0022** | **1.0300 ± 0.0358** | **1.2881 ± 0.0292** | **1.2565 ± 0.0069** | **0.8116 ± 0.0005** |
| No-Rewiring | 0.7945 ± 0.0080 | 0.7860 ± 0.0126 | 1.1280 ± 0.0302 | 1.3922 ± 0.0375 | 1.3437 ± 0.0347 | 0.7840 ± 0.0137 |
| Chem-Topology Only | 0.7949 ± 0.0083 | 0.7866 ± 0.0158 | 1.1058 ± 0.0415 | 1.3771 ± 0.0502 | 1.3419 ± 0.0435 | 0.7839 ± 0.0201 |
| CGLR-Topology Only | 0.7940 ± 0.0045 | 0.7852 ± 0.0147 | 1.0757 ± 0.0462 | 1.3656 ± 0.0559 | 1.3457 ± 0.0407 | 0.7796 ± 0.0077 |
| Compatibility Flag | 0.8034 ± 0.0039 | 0.8076 ± 0.0093 | 1.0347 ± 0.0128 | 1.3099 ± 0.0191 | 1.2819 ± 0.0274 | 0.7981 ± 0.0073 |
| Random-Matched (s11) | 0.7823 ± 0.0043 | 0.7605 ± 0.0108 | 1.1342 ± 0.0230 | 1.4451 ± 0.0313 | 1.4116 ± 0.0272 | 0.7494 ± 0.0116 |
| Random-Matched (s22) | 0.7825 ± 0.0030 | 0.7651 ± 0.0029 | 1.1930 ± 0.0643 | 1.4844 ± 0.0432 | 1.4001 ± 0.0073 | 0.7547 ± 0.0055 |
| Random-Matched (s33) | 0.8044 ± 0.0056 | 0.8064 ± 0.0079 | 1.0786 ± 0.0181 | 1.3611 ± 0.0200 | 1.2858 ± 0.0235 | 0.7991 ± 0.0106 |
| Fixed-K2 | 0.7907 ± 0.0143 | 0.7786 ± 0.0232 | 1.1417 ± 0.0610 | 1.4252 ± 0.0626 | 1.3629 ± 0.0613 | 0.7743 ± 0.0286 |
| Fixed-K4 | 0.7963 ± 0.0091 | 0.7922 ± 0.0210 | 1.0826 ± 0.0086 | 1.3550 ± 0.0134 | 1.3255 ± 0.0607 | 0.7886 ± 0.0183 |
| Fixed-K6 | 0.7864 ± 0.0149 | 0.7734 ± 0.0292 | 1.1119 ± 0.0594 | 1.4026 ± 0.0648 | 1.3759 ± 0.0767 | 0.7664 ± 0.0292 |
| Degree-Permuted (s11) | 0.7981 ± 0.0024 | 0.7985 ± 0.0006 | 1.1053 ± 0.0093 | 1.3551 ± 0.0061 | 1.3088 ± 0.0018 | 0.7904 ± 0.0050 |
| Degree-Permuted (s22) | 0.7980 ± 0.0072 | 0.7993 ± 0.0124 | 1.0886 ± 0.0364 | 1.3517 ± 0.0405 | 1.3061 ± 0.0357 | 0.7899 ± 0.0153 |
| Degree-Permuted (s33) | 0.7899 ± 0.0123 | 0.7833 ± 0.0256 | 1.1246 ± 0.0634 | 1.4008 ± 0.0639 | 1.3498 ± 0.0696 | 0.7736 ± 0.0272 |
| **CASF-2013** | | | | | | |
| CGLR-PLA (Full) | **0.7686 ± 0.0054** | **0.7341 ± 0.0083** | **1.2127 ± 0.0408** | **1.5402 ± 0.0302** | **1.5282 ± 0.0204** | **0.7275 ± 0.0103** |
| No-Rewiring | 0.7463 ± 0.0124 | 0.6905 ± 0.0243 | 1.3578 ± 0.0537 | 1.6943 ± 0.0627 | 1.6271 ± 0.0517 | 0.6843 ± 0.0287 |
| Chem-Topology Only | 0.7652 ± 0.0053 | 0.7261 ± 0.0137 | 1.2625 ± 0.0189 | 1.5680 ± 0.0361 | 1.5472 ± 0.0324 | 0.7244 ± 0.0167 |
| CGLR-Topology Only | 0.7593 ± 0.0026 | 0.7227 ± 0.0122 | 1.2368 ± 0.0076 | 1.5615 ± 0.0308 | 1.5555 ± 0.0286 | 0.7106 ± 0.0082 |
| Compatibility Flag | 0.7629 ± 0.0070 | 0.7278 ± 0.0126 | 1.2360 ± 0.0147 | 1.5505 ± 0.0313 | 1.5433 ± 0.0300 | 0.7162 ± 0.0162 |
| Random-Matched (s11) | 0.7580 ± 0.0029 | 0.7070 ± 0.0199 | 1.2755 ± 0.0078 | 1.6139 ± 0.0510 | 1.5910 ± 0.0445 | 0.7002 ± 0.0171 |
| Random-Matched (s22) | 0.7359 ± 0.0054 | 0.6587 ± 0.0285 | 1.3545 ± 0.0339 | 1.7256 ± 0.0584 | 1.6922 ± 0.0551 | 0.6518 ± 0.0229 |
| Random-Matched (s33) | 0.7458 ± 0.0017 | 0.6813 ± 0.0113 | 1.3121 ± 0.0197 | 1.6673 ± 0.0224 | 1.6474 ± 0.0239 | 0.6792 ± 0.0050 |
| Fixed-K2 | 0.7581 ± 0.0090 | 0.7091 ± 0.0093 | 1.2826 ± 0.0277 | 1.6222 ± 0.0313 | 1.5870 ± 0.0212 | 0.7059 ± 0.0182 |
| Fixed-K4 | 0.7613 ± 0.0149 | 0.7172 ± 0.0327 | 1.2659 ± 0.0507 | 1.5743 ± 0.0598 | 1.5663 ± 0.0760 | 0.7152 ± 0.0367 |
| Fixed-K6 | 0.7615 ± 0.0068 | 0.7098 ± 0.0116 | 1.2487 ± 0.0207 | 1.6067 ± 0.0230 | 1.5852 ± 0.0265 | 0.7092 ± 0.0143 |
| Degree-Permuted (s11) | 0.7641 ± 0.0065 | 0.7227 ± 0.0163 | 1.2700 ± 0.0431 | 1.5921 ± 0.0349 | 1.5552 ± 0.0388 | 0.7249 ± 0.0149 |
| Degree-Permuted (s22) | 0.7515 ± 0.0041 | 0.7012 ± 0.0072 | 1.2980 ± 0.0321 | 1.6190 ± 0.0299 | 1.6048 ± 0.0160 | 0.6934 ± 0.0089 |
| Degree-Permuted (s33) | 0.7489 ± 0.0142 | 0.6888 ± 0.0289 | 1.3191 ± 0.0332 | 1.6569 ± 0.0532 | 1.6301 ± 0.0631 | 0.6816 ± 0.0343 |
| **CSAR-HiQ** | | | | | | |
| CGLR-PLA (Full) | **0.7696 ± 0.0151** | **0.7525 ± 0.0286** | **1.1953 ± 0.0517** | **1.5112 ± 0.0737** | **1.4505 ± 0.0723** | **0.7390 ± 0.0318** |
| No-Rewiring | 0.7386 ± 0.0300 | 0.6920 ± 0.0529 | 1.2944 ± 0.0557 | 1.6292 ± 0.0663 | 1.5869 ± 0.1102 | 0.6624 ± 0.0719 |
| Chem-Topology Only | 0.7569 ± 0.0212 | 0.7288 ± 0.0325 | 1.2621 ± 0.0584 | 1.5590 ± 0.0895 | 1.5078 ± 0.0745 | 0.7107 ± 0.0501 |
| CGLR-Topology Only | 0.7540 ± 0.0020 | 0.7179 ± 0.0166 | 1.2392 ± 0.0304 | 1.5629 ± 0.0431 | 1.5350 ± 0.0373 | 0.7060 ± 0.0006 |
| Compatibility Flag | 0.7542 ± 0.0332 | 0.7215 ± 0.0755 | 1.2187 ± 0.0919 | 1.5579 ± 0.1638 | 1.5151 ± 0.1668 | 0.6955 ± 0.0805 |
| Random-Matched (s11) | 0.7550 ± 0.0112 | 0.7209 ± 0.0254 | 1.2365 ± 0.0623 | 1.5411 ± 0.0602 | 1.5272 ± 0.0573 | 0.6968 ± 0.0281 |
| Random-Matched (s22) | 0.7511 ± 0.0073 | 0.7064 ± 0.0159 | 1.2358 ± 0.0201 | 1.5645 ± 0.0364 | 1.5606 ± 0.0354 | 0.6852 ± 0.0186 |
| Random-Matched (s33) | 0.7468 ± 0.0066 | 0.6963 ± 0.0144 | 1.2811 ± 0.0196 | 1.5916 ± 0.0207 | 1.5828 ± 0.0307 | 0.6814 ± 0.0164 |
| Fixed-K2 | 0.7519 ± 0.0228 | 0.6960 ± 0.0431 | 1.2633 ± 0.0690 | 1.6266 ± 0.1087 | 1.5799 ± 0.0955 | 0.6870 ± 0.0492 |
| Fixed-K4 | 0.7610 ± 0.0187 | 0.7087 ± 0.0369 | 1.2630 ± 0.0571 | 1.5838 ± 0.0617 | 1.5533 ± 0.0799 | 0.7260 ± 0.0360 |
| Fixed-K6 | 0.7502 ± 0.0196 | 0.6782 ± 0.0398 | 1.2599 ± 0.0565 | 1.6209 ± 0.0754 | 1.6181 ± 0.0787 | 0.6876 ± 0.0517 |
| Degree-Permuted (s11) | 0.7631 ± 0.0094 | 0.7250 ± 0.0149 | 1.2402 ± 0.0399 | 1.5463 ± 0.0299 | 1.5187 ± 0.0350 | 0.7182 ± 0.0222 |
| Degree-Permuted (s22) | 0.7180 ± 0.0268 | 0.6431 ± 0.0594 | 1.3543 ± 0.0864 | 1.6992 ± 0.1124 | 1.6831 ± 0.1153 | 0.6142 ± 0.0685 |
| Degree-Permuted (s33) | 0.7478 ± 0.0153 | 0.6899 ± 0.0400 | 1.2779 ± 0.0343 | 1.5974 ± 0.0743 | 1.5936 ± 0.0820 | 0.6903 ± 0.0404 |

*Notes:* ↑ indicates higher is better, whereas ↓ indicates lower is better. Values are reported as mean ± standard deviation over three runs, with the best mean values highlighted in bold. No-Rewiring uses the original chemistry-defined interaction topology. Topology-only variants exclude the five chemical interaction descriptors while retaining geometric edge information. Compatibility Flag uses CGLR topology and replaces the five interaction-type descriptors with a binary indicator of chemical compatibility; geometric edge information is retained.

Labels s11, s22, and s33 denote graph-generation seeds, distinct from the training seeds.

Table S11: Complete results of graph encoder ablations.

| Encoder | CI ↑ | Pearson $r$ ↑ | MAE ↓ | RMSE ↓ | SD ↓ | Spearman $\rho$ ↑ |
|---|---|---|---|---|---|---|
| **CASF-2016** | | | | | | |
| EGNN (CGLR-PLA) | **0.8095 ± 0.0019** | **0.8161 ± 0.0022** | **1.0300 ± 0.0358** | **1.2881 ± 0.0292** | **1.2565 ± 0.0069** | **0.8116 ± 0.0005** |
| GATv2 | 0.7605 ± 0.0454 | 0.7004 ± 0.1212 | 1.5209 ± 0.0683 | 1.8709 ± 0.0855 | 1.5244 ± 0.2393 | 0.7157 ± 0.0941 |
| GCN | 0.8063 ± 0.0056 | 0.8128 ± 0.0132 | 1.0751 ± 0.0437 | 1.3450 ± 0.0558 | 1.2661 ± 0.0403 | 0.8046 ± 0.0101 |
| GraphSAGE | 0.7940 ± 0.0091 | 0.7940 ± 0.0171 | 1.0899 ± 0.0070 | 1.3710 ± 0.0178 | 1.3208 ± 0.0480 | 0.7789 ± 0.0156 |
| **CASF-2013** | | | | | | |
| EGNN (CGLR-PLA) | **0.7686 ± 0.0054** | **0.7341 ± 0.0083** | **1.2127 ± 0.0408** | **1.5402 ± 0.0302** | **1.5282 ± 0.0204** | **0.7275 ± 0.0103** |
| GATv2 | 0.7236 ± 0.0436 | 0.6281 ± 0.1148 | 1.5861 ± 0.0869 | 1.9559 ± 0.0900 | 1.7311 ± 0.1996 | 0.6341 ± 0.0952 |
| GCN | 0.7579 ± 0.0020 | 0.7193 ± 0.0056 | 1.2641 ± 0.0099 | 1.5857 ± 0.0185 | 1.5637 ± 0.0132 | 0.7081 ± 0.0025 |
| GraphSAGE | 0.7519 ± 0.0106 | 0.7048 ± 0.0199 | 1.2976 ± 0.0129 | 1.6240 ± 0.0265 | 1.5961 ± 0.0438 | 0.6901 ± 0.0232 |
| **CSAR-HiQ** | | | | | | |
| EGNN (CGLR-PLA) | **0.7696 ± 0.0151** | **0.7525 ± 0.0286** | **1.1953 ± 0.0517** | **1.5112 ± 0.0737** | **1.4505 ± 0.0723** | **0.7390 ± 0.0318** |
| GATv2 | 0.7319 ± 0.0115 | 0.6720 ± 0.0350 | 1.4949 ± 0.0828 | 1.8895 ± 0.1096 | 1.6313 ± 0.0684 | 0.6528 ± 0.0297 |
| GCN | 0.7483 ± 0.0134 | 0.7074 ± 0.0292 | 1.3293 ± 0.0142 | 1.7088 ± 0.0183 | 1.5571 ± 0.0659 | 0.6878 ± 0.0353 |
| GraphSAGE | 0.7672 ± 0.0227 | 0.7248 ± 0.0458 | 1.2441 ± 0.0549 | 1.6120 ± 0.0555 | 1.5149 ± 0.1061 | 0.7283 ± 0.0465 |

*Notes:* ↑ indicates higher is better, whereas ↓ indicates lower is better. Values are reported as mean ± standard deviation over three runs, with the best mean values highlighted in bold. Only the graph encoder was replaced; the CGLR interaction graphs and the remaining framework components were retained.

Table S12: Complete results of readout ablations.

| Readout variant | CI ↑ | Pearson $r$ ↑ | MAE ↓ | RMSE ↓ | SD ↓ | Spearman $\rho$ ↑ |
|---|---|---|---|---|---|---|
| **CASF-2016** | | | | | | |
| CGLR-PLA (Full) | 0.8095 ± 0.0019 | 0.8161 ± 0.0022 | **1.0300 ± 0.0358** | **1.2881 ± 0.0292** | 1.2565 ± 0.0069 | 0.8116 ± 0.0005 |
| w/o Contact Attention | **0.8129 ± 0.0134** | **0.8184 ± 0.0202** | 1.0550 ± 0.0381 | 1.3112 ± 0.0350 | **1.2480 ± 0.0617** | **0.8174 ± 0.0273** |
| w/o Max Pooling | 0.7691 ± 0.0066 | 0.7345 ± 0.0162 | 1.1884 ± 0.0340 | 1.5006 ± 0.0380 | 1.4749 ± 0.0377 | 0.7312 ± 0.0173 |
| w/o Mean Pooling | 0.7974 ± 0.0032 | 0.7901 ± 0.0089 | 1.0930 ± 0.0625 | 1.3765 ± 0.0769 | 1.3325 ± 0.0249 | 0.7880 ± 0.0083 |
| Global Mean–Max | 0.7948 ± 0.0083 | 0.7921 ± 0.0126 | 1.0770 ± 0.0222 | 1.3589 ± 0.0200 | 1.3267 ± 0.0354 | 0.7791 ± 0.0161 |
| **CASF-2013** | | | | | | |
| CGLR-PLA (Full) | **0.7686 ± 0.0054** | **0.7341 ± 0.0083** | **1.2127 ± 0.0408** | **1.5402 ± 0.0302** | **1.5282 ± 0.0204** | **0.7275 ± 0.0103** |
| w/o Contact Attention | 0.7586 ± 0.0072 | 0.7147 ± 0.0119 | 1.2770 ± 0.0133 | 1.5922 ± 0.0171 | 1.5741 ± 0.0270 | 0.7099 ± 0.0163 |
| w/o Max Pooling | 0.7470 ± 0.0074 | 0.6877 ± 0.0165 | 1.3274 ± 0.0465 | 1.6465 ± 0.0472 | 1.6336 ± 0.0347 | 0.6794 ± 0.0190 |
| w/o Mean Pooling | 0.7543 ± 0.0112 | 0.7080 ± 0.0231 | 1.2721 ± 0.0278 | 1.6103 ± 0.0357 | 1.5885 ± 0.0520 | 0.6992 ± 0.0218 |
| Global Mean–Max | 0.7481 ± 0.0058 | 0.6956 ± 0.0127 | 1.2896 ± 0.0372 | 1.6362 ± 0.0228 | 1.6168 ± 0.0275 | 0.6850 ± 0.0145 |
| **CSAR-HiQ** | | | | | | |
| CGLR-PLA (Full) | **0.7696 ± 0.0151** | **0.7525 ± 0.0286** | **1.1953 ± 0.0517** | **1.5112 ± 0.0737** | **1.4505 ± 0.0723** | **0.7390 ± 0.0318** |
| w/o Contact Attention | 0.7537 ± 0.0242 | 0.7041 ± 0.0372 | 1.2526 ± 0.0312 | 1.5991 ± 0.0334 | 1.5634 ± 0.0830 | 0.6993 ± 0.0521 |
| w/o Max Pooling | 0.6948 ± 0.0531 | 0.5879 ± 0.0937 | 1.4118 ± 0.1299 | 1.7871 ± 0.1485 | 1.7714 ± 0.1605 | 0.5426 ± 0.1331 |
| w/o Mean Pooling | 0.7538 ± 0.0143 | 0.7156 ± 0.0236 | 1.2568 ± 0.0305 | 1.5565 ± 0.0386 | 1.5395 ± 0.0523 | 0.7045 ± 0.0313 |
| Global Mean–Max | 0.7409 ± 0.0210 | 0.6874 ± 0.0473 | 1.3350 ± 0.0609 | 1.6613 ± 0.0718 | 1.5974 ± 0.1020 | 0.6757 ± 0.0557 |

*Notes:* ↑ indicates higher is better, whereas ↓ indicates lower is better. Values are reported as mean ± standard deviation over three runs, with the best mean values highlighted in bold. Global Mean–Max replaces the separated molecular readout with global mean–max pooling over all nodes.
